# An Asymmetric Bimolecular Fluorescence Complementation Assay Identifies Drugs That Reduce α-Synuclein Expression

**DOI:** 10.64898/2026.11.27.769688

**Authors:** Chiara Vecchi, Dino Gasparotto, Ilaria Zeni, Nicole Innocenti, Elisa Nicolini, Sacha Genovesi, Michael Pancher, Alessandro Mattè, Pamela Gatto, Viktoryia Sidarovich, Valentina Adami, Emiliano Biasini

**Author notes:** These authors contributed equally (Chiara Vecchi, Dino Gasparotto).

## Abstract

Reducing the cellular burden of α-synuclein (ASYN) is a rational disease-modifying strategy for Parkinson’s disease and related synucleinopathies, but the discovery of small molecules that lower ASYN has been limited by the absence of scalable, direct cellular readouts of its abundance. Here we describe LIPS-ASYN, a bimolecular fluorescence complementation assay in which a doxycycline-inducible ASYN-GFP11 fusion complements a constitutively expressed cytosolic GFP1-10 fragment, reconstituting superfolder GFP fluorescence in proportion to newly synthesized ASYN. A clonal HEK293 Flp-In™ T-REx™ line showed no detectable leakage, near-complete induction of GFP-positive cells, and screening-grade Z′-factor values. Complementation strictly required a cytosolic GFP_1-10_, confirming that the readout reports on ASYN in its physiological compartment. Screening a library of ∼2,000 approved drugs, natural products, and preclinical molecules, identified 25 ASYN reducers after removal of pan-assay interference compounds. Five non-cytotoxic reducers were characterized across eight-point dose-response series by imaging, western blotting and resazurin assays. Harmine, a β-carboline alkaloid, was the most potent, but gedunin, a tetranortriterpenoid from Azadirachta indica and related Meliaceae, proved the most concordant between imaging and protein-level readouts and was therefore carried forward. Gedunin also lowered endogenous ASYN in SK-MEL-5 cells without appreciable cytotoxicity. By coupling ASYN abundance to a scalable fluorescence readout in living cells, LIPS-ASYN brings an intrinsically disordered target refractory to structure-based drug design within reach of chemical screening, with potential application to several other proteinopathies.

**Highlights:**

- A split-GFP complementation assay reports on newly synthesized α-synuclein in living cells
- The readout is restricted to the cytosol, the physiological compartment of α-synuclein
- A high-throughput screen of pharmacologically active compounds identifies α-synuclein reducers
- Gedunin lowers both reporter and endogenous α-synuclein without affecting cell viability

**In brief:** Vecchi and Gasparotto et al. adapt a split-GFP platform called LIPS to a cytosolic target, the protein α-synuclein, whose accumulation and aggregation underlie Parkinson’s disease and the other synucleinopathies. The resulting assay reads out newly made α-synuclein in real time in living cells. A screen of 2,000 pharmacologically active compounds identifies 25 reducers, among them gedunin, a tetranortriterpenoid from the Meliaceae, which lowers both the reporter and the endogenous protein. The work extends the platform from its original secretory-pathway application to a cytosolic target.

**MOTIVATION:** Lowering α-synuclein is among the best-grounded disease-modifying strategies for Parkinson’s disease, since duplication and triplication of the wild-type SNCA locus cause disease and gene dosage tracks its severity and age at onset. Small-molecule discovery has nonetheless been bottlenecked by the available cellular readouts. Biochemical quantification is terminal and low-throughput, full-length fluorescent fusions perturb an intrinsically disordered protein, and aggregation-based reporters measure self-association rather than abundance. To address these issues, we built an asymmetric split-GFP complementation assay that reports directly on newly synthesized α-synuclein in the cytosol, enabling scalable phenotypic screens against an intrinsically disordered target that largely eludes structure-based, rational drug design.

## INTRODUCTION

α-Synuclein (ASYN) is a 140-residue, intrinsically disordered protein abundantly expressed in presynaptic terminals, where it participates in synaptic vesicle trafficking, SNARE complex assembly and neurotransmitter release^1,2^. Its misfolding and progressive assembly into oligomers and amyloid fibrils is the defining molecular lesion of the synucleinopathies, a group of neurodegenerative disorders comprising Parkinson’s disease (PD), dementia with Lewy bodies and multiple system atrophy^3^. Aggregated ASYN is the principal constituent of Lewy bodies and Lewy neurites, and its deposition correlates with neuronal dysfunction and loss in the substantia nigra and beyond^4,5^. Several converging lines of evidence place the amount of ASYN at the center of disease risk. Missense mutations in SNCA cause autosomal dominant PD^6^, but duplication and triplication of the wild-type locus are equally pathogenic, with gene dosage tracking disease severity and age at onset^7^. Common variants in the SNCA promoter that modestly raise expression are among the most robust risk factors identified by genome-wide association studies^8,9^. Conversely, aggregation is a concentration-dependent nucleation process, so even partial reduction of the soluble pool is expected to delay nucleation disproportionately^10,11^. Lowering ASYN has therefore emerged as one of the most mechanistically grounded disease-modifying strategies in the field, and is currently being pursued clinically with antisense oligonucleotides and RNA-interference approaches ^12^. Small molecules capable of reducing cellular ASYN would complement these modalities with oral bioavailability, brain penetrance and reversible pharmacology, but their discovery has been hampered by the available cellular readouts. Immunoassays and western blotting quantify total protein reliably but are endpoint, low-throughput and insensitive to the kinetics of newly synthesized protein. Full-length fluorescent fusions report on abundance continuously, yet the fluorophore itself is bulky enough to perturb the homeostasis of an intrinsically disordered protein, and the long maturation time of the chromophore blunts the temporal resolution with which synthesis can be followed. Aggregation-based bimolecular fluorescence complementation (BiFC) reporters, in which two ASYN molecules each carry a complementary fluorescent fragment, read out self-association rather than expression^13,14^, and therefore conflate changes in abundance with changes in aggregation propensity.

We recently addressed the equivalent problem for the cellular prion protein (PrP), a key factor in prion diseases, by developing the Light-Identification of Protein Suppressors (LIPS), a BiFC-based assay in which a target protein carrying the eleventh β-strand of superfolder GFP (GFP_11_) complements a compartment-restricted GFP_1-10_ fragment, reconstituting fluorescence in proportion to the amount of target protein delivered to that compartment^15,16^. The design exploits an asymmetric split of superfolder GFP into a 16-amino-acid eleventh β-strand and the remaining ten-strand barrel, two fragments whose intrinsically high reconstitution affinity allows them to complement whenever they occupy the same compartment, without requiring a specific protein-protein interaction. In LIPS-PrP^ER^, the GFP_1-10_ reporter was retained in the endoplasmic reticulum (ER) by a calreticulin signal peptide and a KDEL motif, and the assay enabled a high-throughput screen that identified cardiac glycosides as potent PrP suppressors^16^. Because the tag is small and complementation is rapid and effectively irreversible, the signal integrates newly synthesized protein as it appears, with minimal structural perturbation of the target.

Here we test whether this architecture can be transferred from a secretory-pathway protein to a cytosolic protein. GFP_11_ was added to the C-terminus of full-length human ASYN through a flexible linker, while the complementary GFP_1-10_ fragment was expressed constitutively and without targeting information, so that it remains cytosolic, matching the physiological localization of ASYN. An ER-targeted variant was retained as a spatial specificity control. ASYN-GFP_11_ was placed under doxycycline control and integrated at a single genomic site by Flp recombinase-mediated recombination, so that compound treatment precedes protein synthesis and the fluorescent signal reports on nascent rather than steady-state protein, capturing transcriptional, translational and early degradative mechanisms within a single 24-h window. We characterize the resulting LIPS-ASYN assay, establish its specificity and screening-grade performance, employ it to screen a library of ∼2,000 pharmacologically active compounds, and validate the leading hits through orthogonal protein-level and endogenous-expression assays. Together, these findings establish a scalable approach to discover small-molecule modulators of cytosolic ASYN abundance, opening chemical screening to other intrinsically disordered targets that largely elude rational drug design.

## RESULTS

### Engineering an asymmetric split-GFP reporter of cytosolic α-synuclein

BiFC was originally conceived to visualize protein-protein interactions, a purpose for which the two fluorophore fragments must have a low intrinsic propensity to reassemble. The asymmetric split of superfolder GFP into GFP_1-10_ and GFP_11_ inverts this requirement. The two fragments associate avidly whenever they share a compartment, which makes the pair a reporter of co-localization and, by extension, of the abundance of a tagged protein in a defined cellular space. We previously exploited this property to monitor PrP in the ER^16^ and reasoned that the same architecture could be redirected to ASYN in the cytosol. To pursue this goal, we attached GFP_11_ to the C-terminus of full-length human ASYN (residues 1-140) through a flexible GGGSG linker (Figure 1A). This position leaves intact both the N-terminal amphipathic repeats, which mediate membrane binding and contain the conserved KTKEGV motif shared with β- and γ-synuclein (Table 1), and the central NAC region that nucleates aggregation. We cloned ASYN-GFP_11_ into a Flp-In™ vector under a doxycycline (doxy)-inducible promoter bearing two Tet operator sequences, ensuring single-copy, site-specific integration into HEK293 Flp-In™ T-REx™ cells, a line chosen for its defined FRT site, constitutive expression of the Tet repressor and negligible endogenous ASYN. The complementary reporter comprised the first ten β-strands of superfolder GFP expressed constitutively from an EF1α promoter in a lentiviral backbone and carrying no targeting information, so that it distributes throughout the cytosol (GFP_1-10_^Cyt^; Figure 1B). We also generated an ER-restricted variant bearing a calreticulin signal peptide and a C-terminal KDEL motif (ER_1-10_) from the same backbone as a spatial control. Coding sequences of all three constructs are reported in Table 2. The design predicts no fluorescence in the uninduced state, and reconstitution of superfolder GFP in the cytoplasm upon doxy-driven synthesis of ASYN-GFP_11_, in proportion to the amount of newly made protein (Figure 1C). Because compounds can be added before induction, the readout reports specifically on nascent rather than steady-state ASYN.

**Figure 1.**
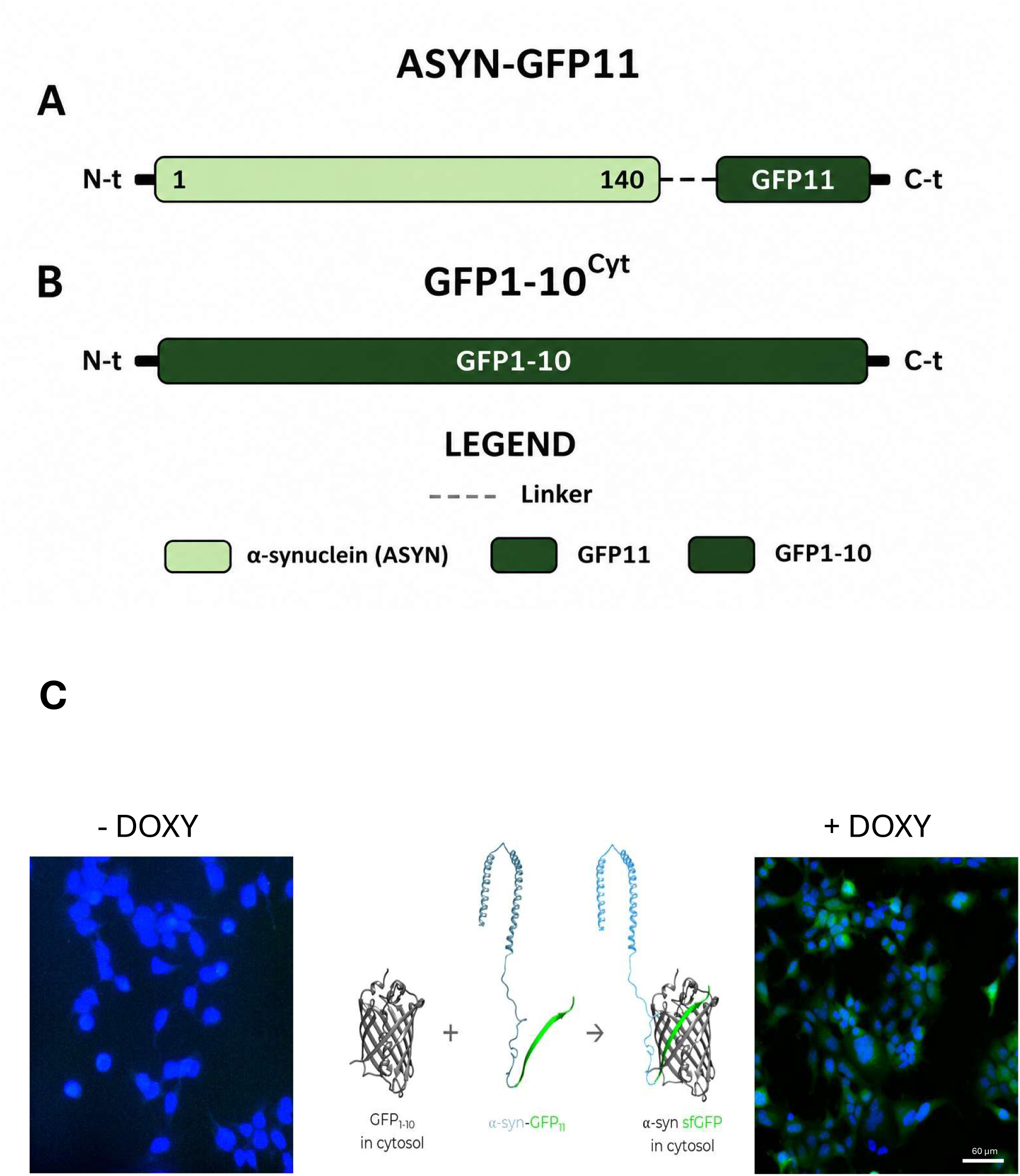
Schematic design of the LIPS-ASYN system and principle of fluorescence complementation. (A) Diagram of the ASYN-GFP_11_ fusion protein. The GFP_11_ fragment, consisting of 16 amino acids corresponding to the eleventh β-strand of superfolder GFP (sfGFP), was attached to the C-terminus of full-length human α-synuclein (residues 1-140) via a short flexible linker sequence. The construct was cloned into a Flp-In™ expression vector under the control of a doxycycline-inducible CMV promoter bearing two downstream Tet operator sequences (Tet-On T-REx™ system), guaranteeing single-site genomic integration upon recombination into HEK293 Flp-In™ T-REx™ cells. The GFP_11_ tag was positioned at the C-terminus to preserve the integrity of both the N-terminal amphipathic domain and the central NAC region of α-synuclein. (B) Diagram of the cytosolic GFP_1-10_ construct (GFP_1-10_^Cyt^). The GFP_1-10_ fragment, comprising the first ten β-strands of the sfGFP β-barrel, is expressed constitutively under the EF1α promoter in a lentiviral backbone without subcellular targeting sequences, ensuring stable cytosolic localization. In contrast to the original LIPS-PrP^ER^ design in which GFP_1-10_ was restricted to the ER lumen via an N-terminal calreticulin signal peptide and a C-terminal KDEL retention sequence, the absence of targeting signals in GFP_1-10_^Cyt^ reflects the cytosolic localization of α-synuclein under physiological conditions. (C) Schematic representation of the LIPS-ASYN fluorescence complementation principle and representative high-content fluorescence images of clone #4 in non-induced (-Doxy) and doxycycline-induced (+Doxy) conditions. GFP_1-10_^Cyt^ is constitutively present in the cytosol of stably transduced cells. In the absence of doxycycline, no ASYN-GFP_11_ is expressed and no sfGFP fluorescence is detected. Upon doxycycline induction, newly synthesized ASYN-GFP_11_ accumulates in the cytosol and spontaneously complements GFP_1-10_^Cyt^, reconstituting a cytoplasmic sfGFP signal proportional to the abundance of α-synuclein. Nuclei were visualized by Hoechst staining (405 nm, blue). Reconstituted sfGFP fluorescence was detected at 488 nm (green). The inducible design ensures that compound treatment precedes protein expression, so the sfGFP readout reflects the effect of each compound on newly synthesized α-synuclein.

**Table 1.** Amino acid sequences of human synucleins α, β, and γ. Sequences are aligned to highlight the presence of the conserved KTKEGV repeat motif, which is shown in blue. This hexapeptide is known to be involved in forming amphipathic α-helices and is repeated in the N-terminal lipid-binding region. Minor sequence variations are observed between the isoforms, with β- and γ-synuclein showing partial conservation of the repeat region. In orange and purple are shown the variant form of the conserved motif. UniProt accession numbers: α-synuclein (P37840), β-synuclein (Q16143), γ-synuclein (O76070).

| **Protein** | **Sequence** |
|---|---|
| **α-Synuclein** | MDVFMKGLSKAKEGVVAAAEKTKQGVAEAAGKTKEGVLYVGSKTKEGVVHGVATVAEKTKEQVTNVGGAVVTGVTAVAQKTVEGAGSIAAATGFVKKDQLGKNEEGAPQEGILEDMPVDPDNEAYEMPSEEGYQDYEPEA |
| **β-Synuclein** | MDVFMKGLSMAKEGVVAAAEKTKQGVTEAAEKTKEGVLYVGSKTREGVVQGVASVAEKTKEQASHLGGAVFSGAGNIAAATGLVKREEFPTDLKPEEVAQEAAEEPLIEPLMEPEGESYEDPPQEEYQEYEPEA |
| **ϒ-Synuclein** | MDVFKKGFSIAKEGVVGAVEKTKQGVTEAAEKTKEGVMYVGAKTKENVVQSVTSVAEKTKEQANAVSEAVVSSVNTVATKTVEEAENIAVTSGVVRKEDLRPSAPQQEGEASKEKEEVAEEAQSGGD |

**Table 2.**
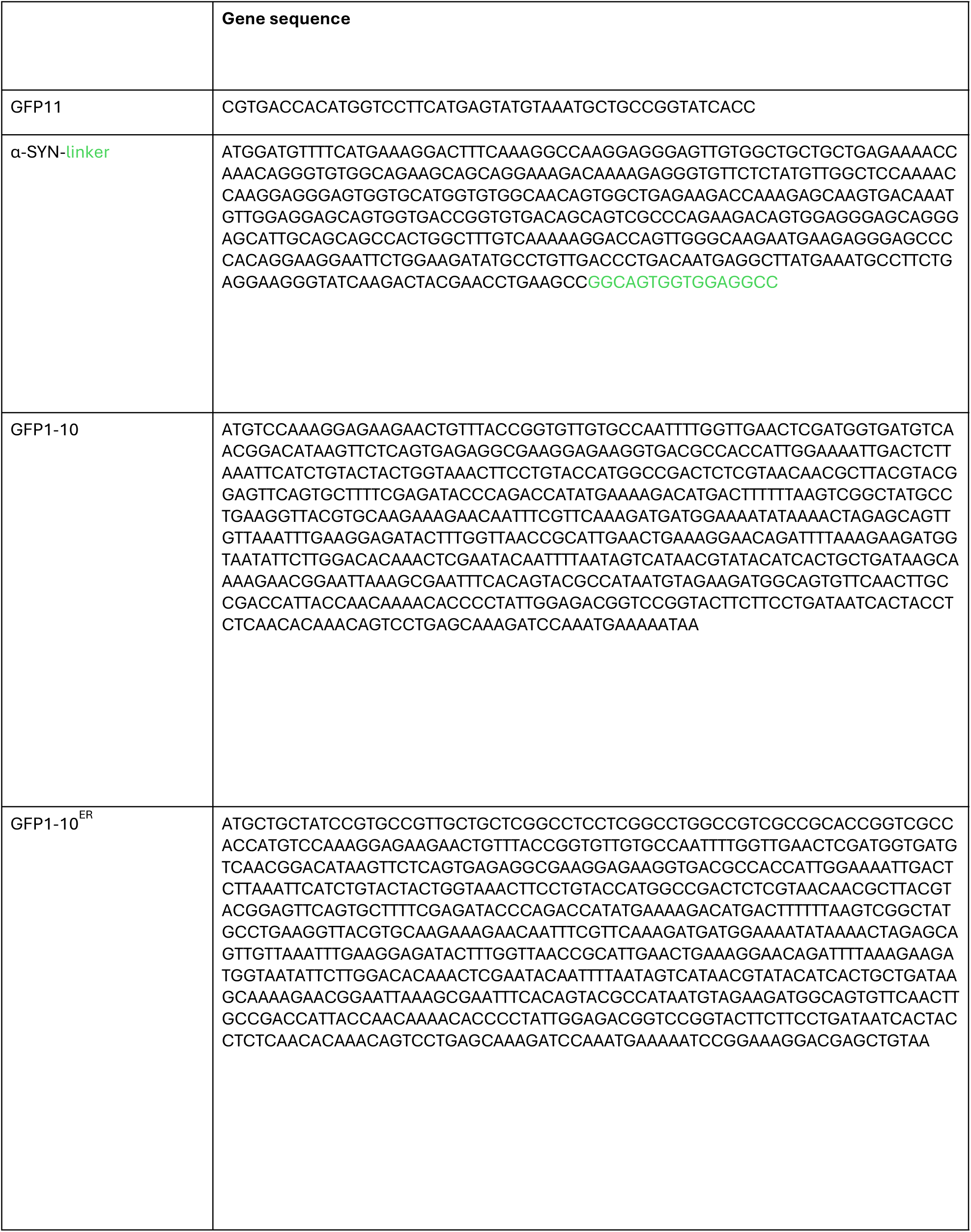
Sequences of the constructs used for BiFC system assembly. Coding DNA sequences (CDS) of the constructs employed in this study: α-Syn-GFP_11_ (including the linker, highlighted in green), cytosolic GFP1–10, and ER-targeted GFP1–10 (ER1–10).

### Isolation and characterization of a LIPS-ASYN reporter clone

Following co-transfection with the Flp recombinase-encoding plasmid pOG44 and two weeks of hygromycin and blasticidin selection, we obtained two independent double-resistant pools (A0 and A1). Both expressed a doxy-dependent band of approximately 21 kDa, consistent with the predicted mass of ASYN-GFP_11_, detectable at 24 h and increased at 48 h, with no signal in the absence of inducer (Figure S1). We transduced both pools with the GFP_1-10_^Cyt^ lentiviral vector and, after triple-antibiotic selection, isolated 40 clones by manual colony picking. Twelve representative clones were screened by western blot before and 24 h after induction (Figure 2). None showed detectable ASYN-GFP_11_ in the absence of doxy, confirming tight transcriptional control by the Tet-On system, while all displayed the expected inducible 21 kDa band at variable levels. In parallel, we assessed all 40 clones by flow cytometry 48 h after induction (Table 3). The majority combined background fluorescence below 2% with more than 85% GFP-positive cells upon induction, indicating efficient complementation across the clonal population. We selected clone #4 for all subsequent work on the basis of high induction efficiency, low basal signal and minimal inter-replicate variability. A time-course analysis of clone #4 showed that ASYN-GFP_11_ accumulated progressively after induction, reaching a plateau between 24 and 36 h, with no detectable signal in uninduced samples at any time point (Figure 3). Levels of GFP_1-10_^Cyt^, detected after stripping with an anti-GFP antibody, remained constant across the series and independent of doxy, as expected for constitutive expression from the EF1α promoter. Flow cytometry reproduced these kinetics at the single-cell level (Figure 4). We gated live single cells on forward and side scatter and on side-scatter width (Figure 4A). Within this population, clone #4 contained 0.86% GFP-positive cells in the absence of doxy and 95.50% after induction (Figure 4B). The fluorescence histogram shifted progressively rightward over a 60-h induction series (Figure 4C), and the GFP-positive fraction rose from 2 h onward to exceed 95% between 24 and 36 h, remaining stable thereafter (Figure 4D). Two further clones, #9 and #20, behaved comparably (Figure S2), reaching 84.80% and 96.50% GFP-positive cells upon induction. High-content imaging confirmed that the reconstituted signal was diffusely cytoplasmic, as expected for monomeric ASYN, appearing from 12 h and increasing until it plateaued between 24 and 36 h, with no fluorescence at 0 h (Figure 5; equivalent imaging time courses for clones #9 and #20 are shown in Figures S3A and S3B). Together these data establish that ASYN-GFP_11_ is expressed in a tightly controlled, time-dependent manner without leakage, and that it efficiently complements a cytosolic GFP_1-10_ fragment that has no intrinsic fluorescence of its own.

**Figure 2.**
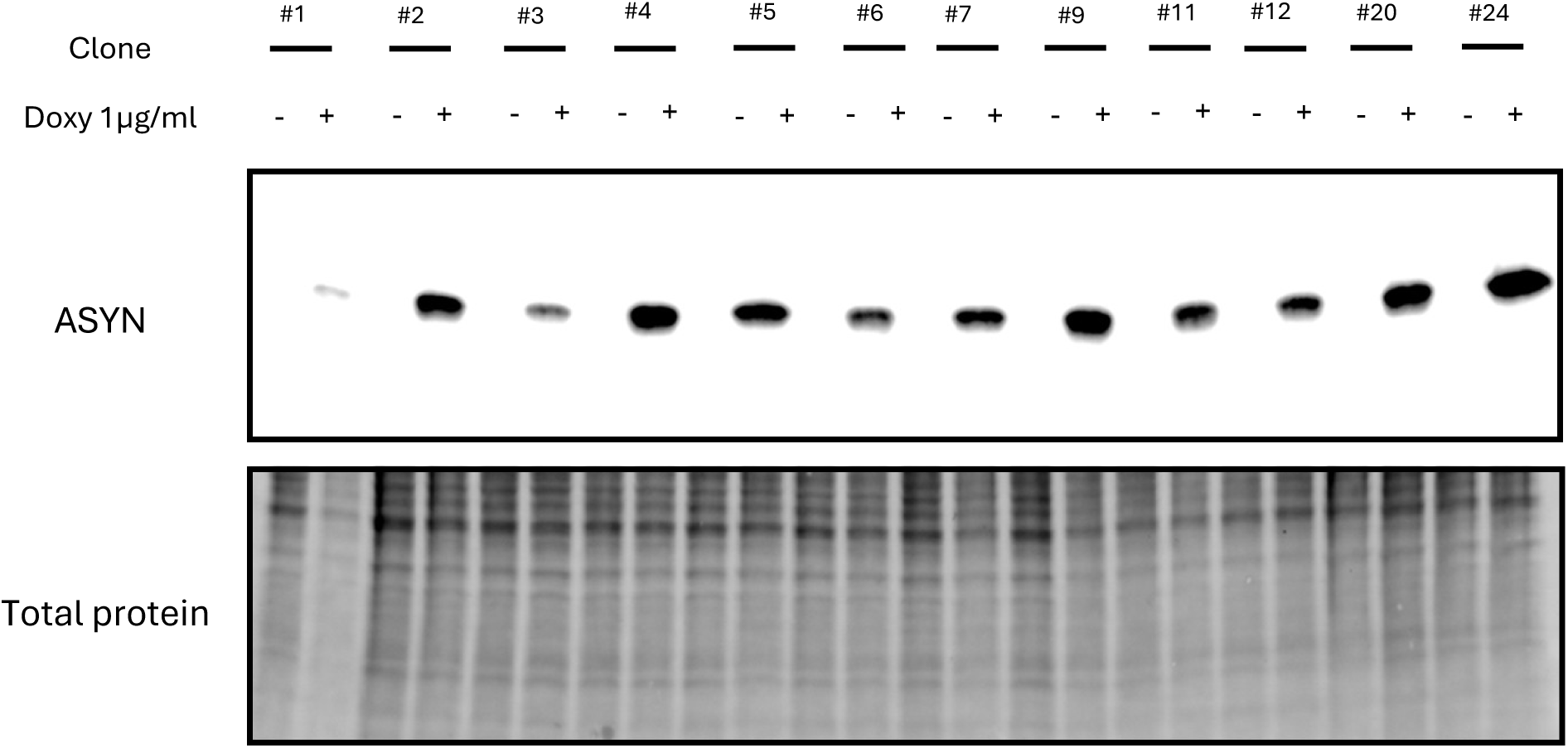
Western blot screening of HEK293 Flp-In™ T-REx™ clones stably expressing inducible ASYN-GFP_11_ and constitutive GFP_1-10_^Cyt^. Twelve representative clones co-expressing ASYN-GFP_11_ and GFP_1-10_^Cyt^ were analyzed by western blot at 0 h (-) and 24 h (+) after induction with doxycycline (1 µg/mL). Lysates were resolved by SDS-PAGE, transferred to PVDF membrane, and probed with an anti-α-synuclein antibody. No detectable ASYN-GFP_11_ expression was observed in the absence of doxycycline in any of the clones, confirming tight transcriptional control by the Tet-On system. Upon induction, all clones showed a doxycycline-dependent band at approximately 21 kDa, consistent with the predicted molecular weight of the ASYN-GFP_11_ fusion protein, albeit at variable expression levels across the clonal population. Total protein loading was assessed by Stain-Free UV detection (bottom panel). Clone #4 was selected for all subsequent experiments based on its combination of high induction efficiency, low basal signal, and minimal inter-replicate variability.

**Figure 3.**
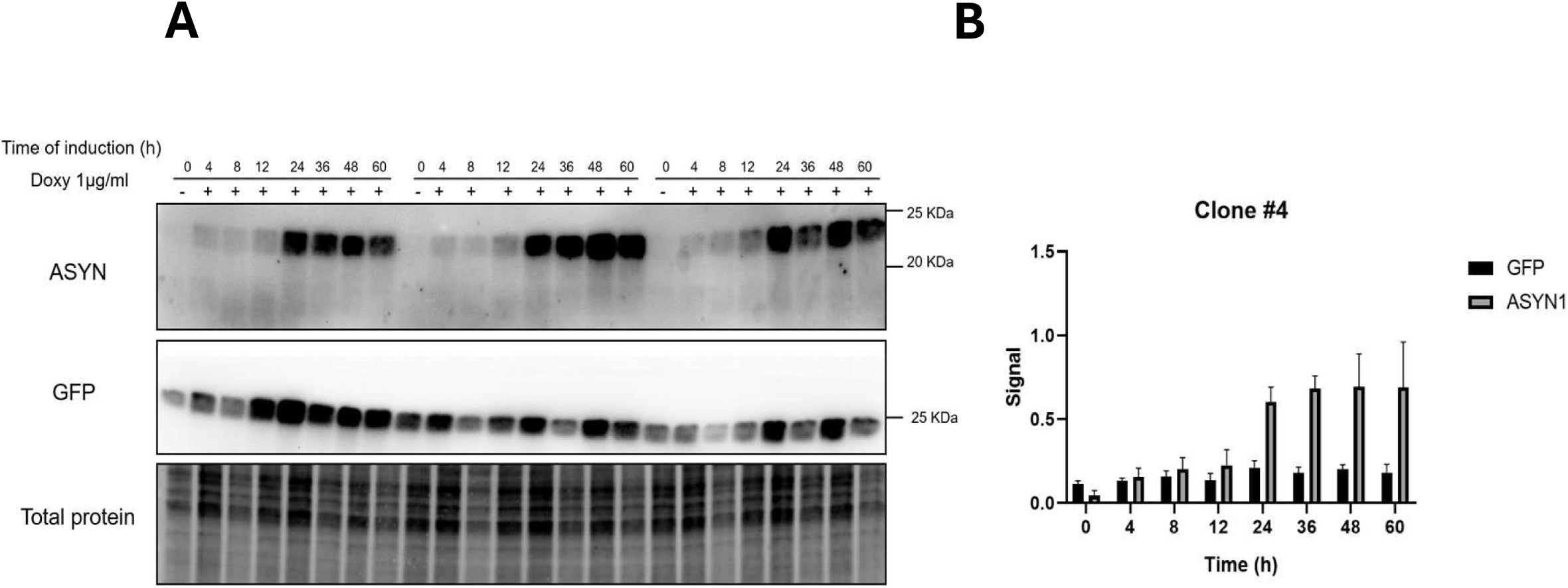
Time-course western blot analysis of ASYN-GFP_11_ and GFP_1-10_^Cyt^ expression. Clone #4 cells were collected at 0, 4, 8, 12, 24, 36, 48, and 60 hours after induction with doxycycline (1 µg/mL). Three independent replicates are shown. Lysates were resolved by SDS-PAGE, transferred to PVDF membrane, and probed sequentially with an anti-α-synuclein antibody (Syn-1; BD Biosciences, 610787; 1:1,000) and an anti-GFP antibody (Proteintech, 50430-2-AP; 1:5,000) after stripping. Prior to immunodetection, proteins were fixed to the membrane with 4% paraformaldehyde to improve retention of the low-molecular-weight α-synuclein. A strong, doxycycline-dependent band was detected at approximately 21 kDa with the anti-α-synuclein antibody, increasing progressively over time and reaching a plateau between 24 and 36 hours. No signal was detected in uninduced conditions (−), confirming the absence of leakage. GFP_1-10_^Cyt^ levels, detected by the anti-GFP antibody, remained stable across all time points and independent of doxycycline treatment, consistent with its constitutive expression under the EF1α promoter. Total protein loading was assessed by Stain-Free UV detection (bottom panel). The bar graph (right) shows densitometric quantification of ASYN-GFP_11_ (ASYN1, grey bars) and GFP_1-10_^Cyt^ (GFP, black bars) signal intensities from three independent replicates, each normalized to the corresponding total protein lane and expressed as mean ± SD.

**Figure 4.**
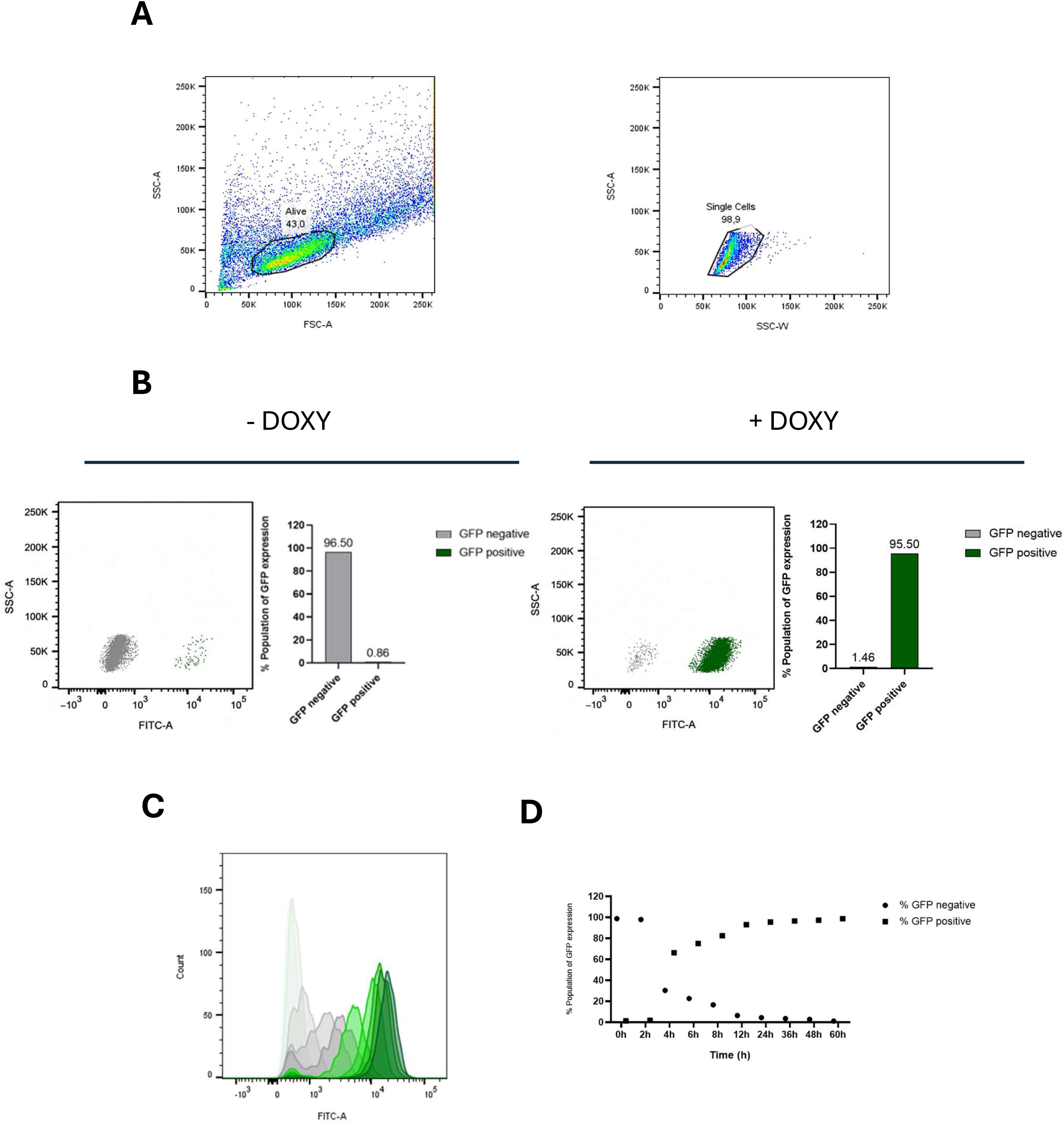
Flow cytometry characterization of clone #4. (A) Sequential gating strategy applied to all flow cytometry experiments in this study. Live cells were identified on a forward scatter area (FSC-A) versus side scatter area (SSC-A) dot plot. The gate labelled “Alive” (43.0% of total events) was drawn to exclude debris and dead cells. Single cells were subsequently isolated by plotting SSC-A versus SSC-width (SSC-W) on the live cell population. Doublets and aggregates were excluded by retaining only events within the “Single Cells” gate (98.9% of live cells). The resulting single live cell population was used for all subsequent fluorescence quantification in the FITC-A channel. (B) Flow cytometry analysis of clone #4 (HEK293 Flp-In™ ASYN-GFP_11_ + GFP_1-10_^Cyt^) 48 hours after induction with doxycycline (1 µg/mL). Dot plots (SSC-A vs. FITC-A) and bar graphs showing the percentage of GFP-negative and GFP-positive cells are presented for non-induced (-Doxy) and doxycycline-induced (+Doxy) conditions. Clone #4 showed 0.86% GFP-positive cells in the absence of doxycycline and 95.50% GFP-positive cells upon induction, demonstrating robust fluorescence complementation with minimal background and confirming tight transcriptional control by the Tet-On system. (C) Overlay histogram of FITC-A fluorescence intensity in clone #4 across a 60-hour doxycycline induction time course. Non-induced cells (grey shades) show no detectable sfGFP signal. Upon induction, a progressive rightward shift in fluorescence intensity is observed over time (green shades, increasing color intensity with induction time), reflecting the time-dependent accumulation of ASYN-GFP_11_ and its complementation with constitutively expressed GFP_1-10_^Cyt^. (D) Quantification of the percentage of GFP-negative (circles) and GFP-positive (squares) cells at 0, 2, 4, 6, 8, 12, 24, 36, 48, and 60 hours post-induction. The GFP-positive population increases progressively from 2 hours, reaching a plateau above 95% between 24 and 36 hours and remaining stable through 60 hours. These kinetics confirm that ASYN-GFP_11_ expression saturates within 24 hours, establishing this time point as the standard induction period for all subsequent screening experiments. Fluorescence was measured on a BD FACSymphony A5 Cell Analyzer (488 nm laser, FITC-A channel); data were analyzed with FlowJo software (version 10). Flow cytometry data for clones #9 and #20 are shown in Supplementary Figure S2.

**Figure 5.**
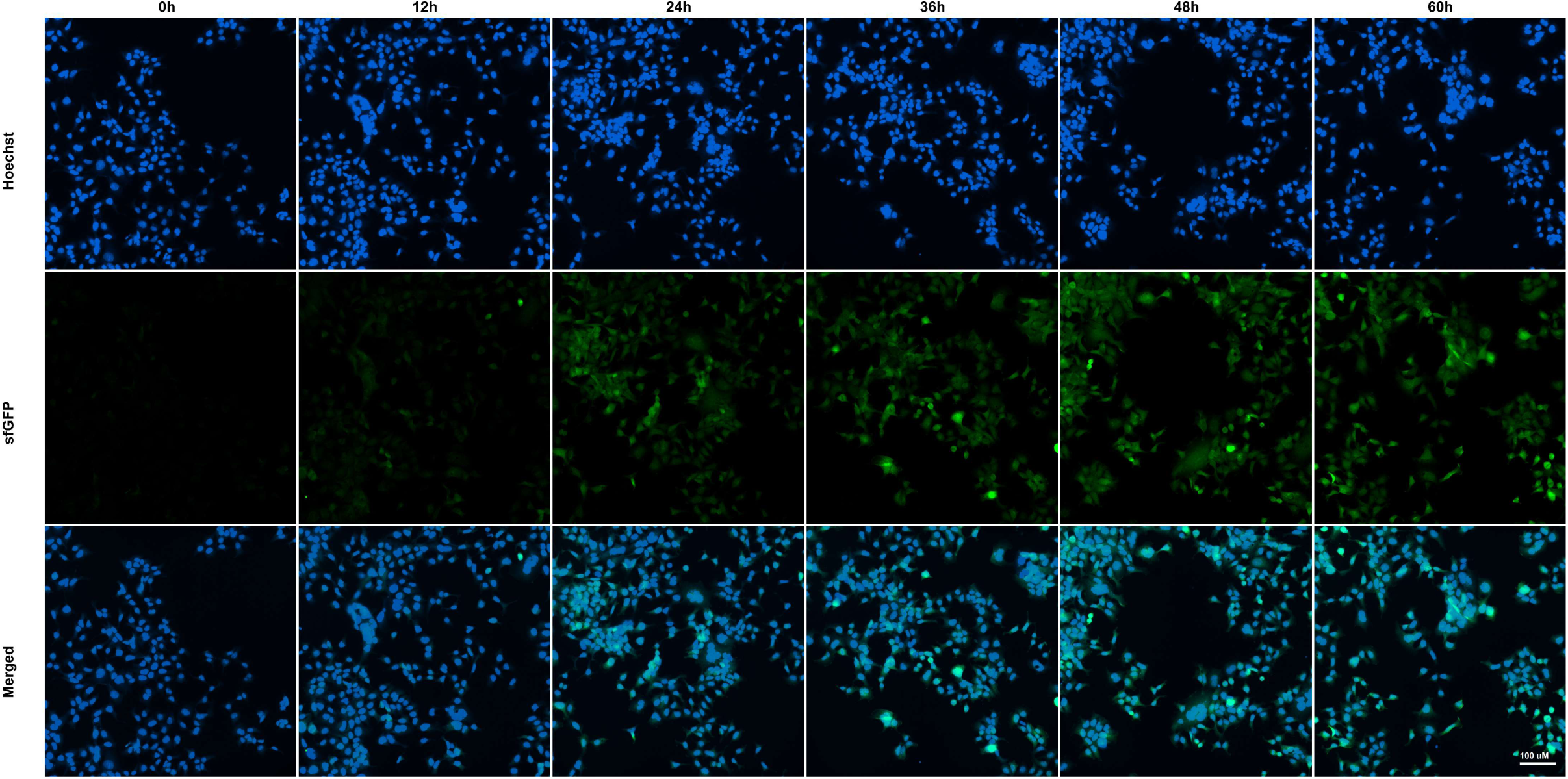
High-content imaging time-course of clone #4. Representative fluorescence images of clone #4 (HEK293 Flp-In™ ASYN-GFP_11_ + GFP_1-10_^Cyt^) acquired at 0, 12, 24, 36, 48, and 60 hours after doxycycline induction (1 µg/mL). For each time point, three channels are shown. Nuclei visualized by Hoechst staining (405 nm, blue; DAPI row), reconstituted sfGFP signal (488 nm, green; GFP row), and merged image (Merged row). No sfGFP fluorescence is detected at 0 hours, confirming the absence of leakage in uninduced conditions. Upon induction, the sfGFP signal appears diffusely distributed in the cytoplasm from 12 hours onward, consistent with the cytosolic localization expected for monomeric α-synuclein, and increases progressively over time, plateauing between 24 and 36 hours under continuous doxycycline exposure. Images were acquired on the ImageXpress Micro Confocal system (IXM-C; Molecular Devices) in widefield mode using a 20× objective.

**Table 3.** Flow cytometry-based quantification of GFP expression across isolated clones. Cells were analyzed after 48 hours of doxycycline induction to assess the reconstitution of GFP fluorescence through complementation of αSyn-GFP_11_ and GFP_1-10_. The percentage of GFP-negative and GFP-positive cells, calculated as “Frequency of Parent” within gated live, single-cell populations. For each clone, both non-induced (–Doxy) and induced (+Doxy) conditions were analyzed to assess background fluorescence and inducibility. The comparison allowed us to evaluate the functionality of the Tet-inducible expression system as well as the efficiency of GFP fragment complementation.

| Clone | % GFP negative | % GFP positive | % GFP negative | % GFP positive |
|---|---|---|---|---|
| #1 | 96 | 1.21 | 1.65 | 95.3 |
| #2 | 87.5 | 1.28 | 9.52 | 85.3 |
| #3 | 97.1 | 0.96 | 2.35 | 93.1 |
| #4 | 96.5 | 0.86 | 1.46 | 95.5 |
| #5 | 92.9 | 2.16 | 2.46 | 90.5 |
| #6 | 94 | 1.18 | 3.25 | 89.6 |
| #7 | 95.5 | 1.24 | 1.95 | 93.2 |
| #8 | 95 | 1.05 | 6.97 | 86.4 |
| #9 | 96.3 | 0 | 2.73 | 84.8 |
| #10 | 96 | 0.21 | 4.06 | 91.2 |
| #12 | 94.9 | 1.34 | 1.08 | 95.5 |
| #13 | 94.3 | 1.31 | 1.37 | 96.8 |
| #14 | 97.4 | 1.13 | 1.69 | 96.5 |
| #15 | 1.24 | 93.7 | 4.98 | 89.0 |
| #16 | 97.9 | 0.47 | 2.89 | 93.8 |
| #17 | 96.4 | 1.45 | 4.66 | 91.1 |
| #18 | 96.4 | 0.65 | 2.01 | 95.8 |
| #19 | 94.4 | 2.06 | 5,36 | 87.1 |
| #20 | 95.5 | 0.22 | 1.71 | 96.5 |
| #21 | 96.4 | 0.72 | 2.49 | 94.9 |
| #22 | 91.8 | 2.79 | 2.12 | 95.3 |
| #23 | 93.1 | 3.88 | 1.15 | 96.3 |
| #24 | 96 | 1.13 | 3.38 | 93.4 |
| #25 | 98.2 | 1.70 | 11.6 | 88.5 |
| #26 | 97.7 | 2.30 | 16.0 | 84.0 |
| #27 | 97.6 | 2.40 | 18.5 | 81.5 |
| #28 | 97.7 | 2.30 | 9.9 | 90.1 |
| #29 | 97.6 | 2.50 | 17.9 | 82.1 |
| #30 | 99.1 | 0.80 | 62.9 | 37.2 |
| #31 | 88.2 | 0.57 | 11.4 | 52.7 |
| #32 | 93.0 | 0.12 | 15.5 | 73.8 |
| #33 | 96.8 | 0.43 | 3.62 | 85.2 |
| #34 | 99.5 | 0.50 | 7.0 | 93.0 |
| #35 | 95.9 | 0.55 | 2.69 | 74.9 |
| #36 | 98.6 | 1.40 | 10.5 | 89.6 |
| #37 | 97.1 | 0.38 | 2.99 | 85.6 |
| #38 | 97.3 | 0.31 | 3.11 | 81.4 |
| #39 | 95.8 | 0.05 | 10.2 | 72.6 |
| #40 | 87.9 | 0.51 | 8.18 | 72.1 |

### Fluorescence complementation requires a cytosolic GFP_1-10_ partner

We used two controls to establish that the signal depends strictly on co-localization of the two fragments in the cytosol. Cells expressing ASYN-GFP_11_ in the absence of any GFP_1-10_ fragment showed no difference in fluorescence intensity between uninduced and induced conditions by flow cytometry, and no detectable signal by imaging at either 24 or 48 h (Figure 6). Likewise, cells co-expressing ASYN-GFP_11_ with the ER-targeted ER1-10 reporter produced no complementation at any time point examined (Figure 7), mirroring in reverse the earlier observation that replacing the ER-restricted reporter with a cytosolic one abolishes the LIPS-PrP^ER^ signal^16^. Fluorescence in the LIPS-ASYN system therefore reports specifically on ASYN-GFP_11_ encountering GFP_1-10_ in the cytosol, the compartment in which ASYN physiologically resides.

**Figure 6.**
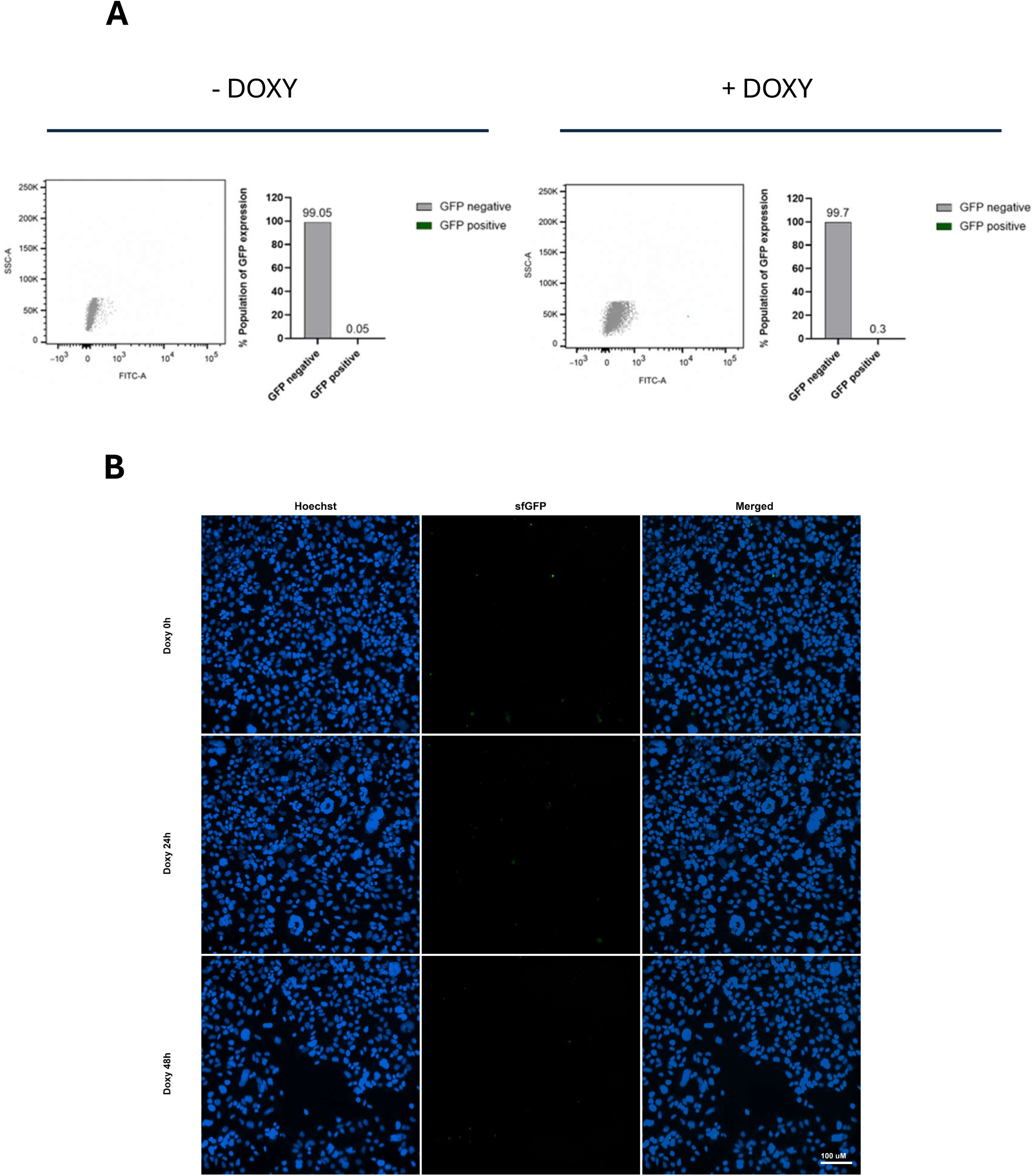
Flow cytometry and microscopy analysis of ASYN-GFP_11_ complementation. (A) Cells expressing ASYN-GFP_11_ were analyzed 48 h after doxycycline induction (1 ug/ml) and then evaluated with BD FACSymphony™ A5 Cell Analyzer. No difference in fluorescence intensity (FITC-A) was observed between −doxy and +doxy conditions in the two different clones. (B) Cells expressing ASYN-GFP_11_ were analyzed using the ImageXpress micro-confocal system. Induction was per-formed with doxycycline at 1 mug/ml at 24 h and 48 h. Images were acquired at 405 nm (Hoechst) to detect cell nuclei and at 488 nm (sfGFP). The merged signal was obtained by overlapping both the Hoechst and sfGFP channels. No detectable sfGFP signal was observed, indicating the absence of fluorescence complementation.

**Figure 7.**
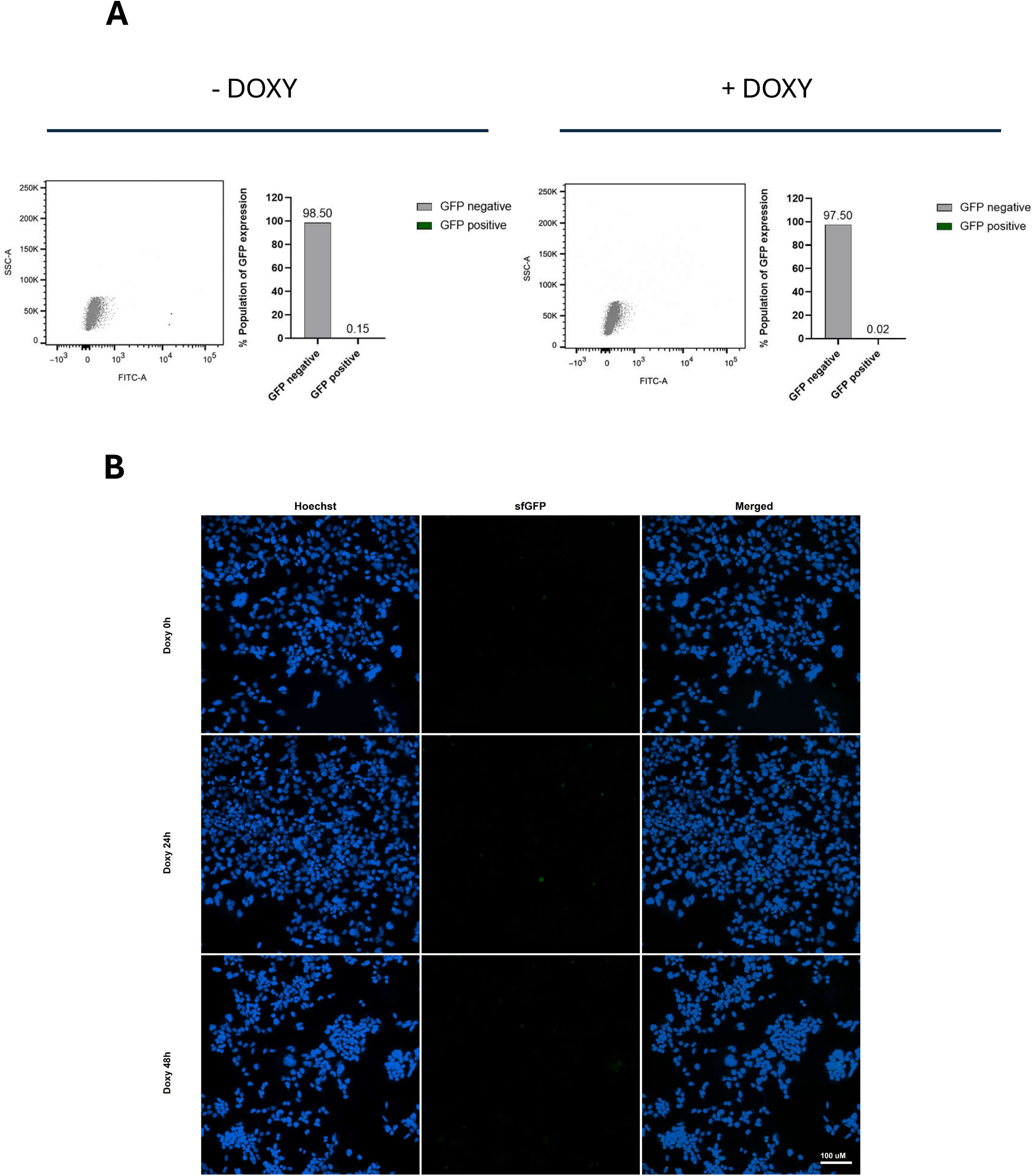
Flow cytometry and microscopy analysis of complementation of ASYN-GFP_11_ + ER1-10 cells. (A) Cells expressing ASYN-GFP_11_ + ER1-10 were analyzed 48 h after doxycycline induction (with 1 mug/ml) and then evaluated with BD FACSymphonyTM A5 Cell Analyzer. No difference in fluorescence intensity (FITC-A) was observed between −doxy and +doxy conditions in the two different clones. (B) Cells expressing ASYN-GFP_11_ + ER1-10 were analyzed using the ImageXpress® micro-confocal system. Images were taken at different time points (0, 24, 48 h) post-induction. Induction was performed with doxycycline at 1 mug/ml. Images were acquired at 405 nm (Hoechst) to detect cell nuclei and at 488 nm (sfGFP). Merge signal was obtained by overlapping both the Hoechst and sfGFP channels. No detectable sfGFP signal was observed, indicating the absence of fluorescence complementation.

### Assay optimization for high-throughput screening

To adapt LIPS-ASYN to automated screening we established an image-analysis pipeline and determined the optimal induction window. We segmented nuclei from the Hoechst channel in MetaXpress software and radially expanded the mask to approximate the cytoplasm, from which the average per-cell superfolder GFP intensity was extracted (Figure 8A). In uninduced wells no cytoplasmic mask was generated, as no positive cells were present. Upon induction, the pipeline correctly identified GFP-positive cells and captured their diffuse cytoplasmic signal. Using these per-cell intensities, the Z′-factor, a surrogate coefficient reflecting statistical effect size, rose from 0.21 at 12 h to above 0.5 by 24 h and peaked at 0.62 at 48 h before declining slightly at 60 h (Figure 8B). Since values above 0.5 are considered ideal for cell-based assays, we adopted 24 h as the standard induction period, giving robust separation while keeping the assay short. Clone #4 outperformed clones #9 and #20 at every time point in the same analysis, exceeding a Z′ of 0.5 from 12 h onward, which confirmed its selection (Figure S3C).

**Figure 8.**
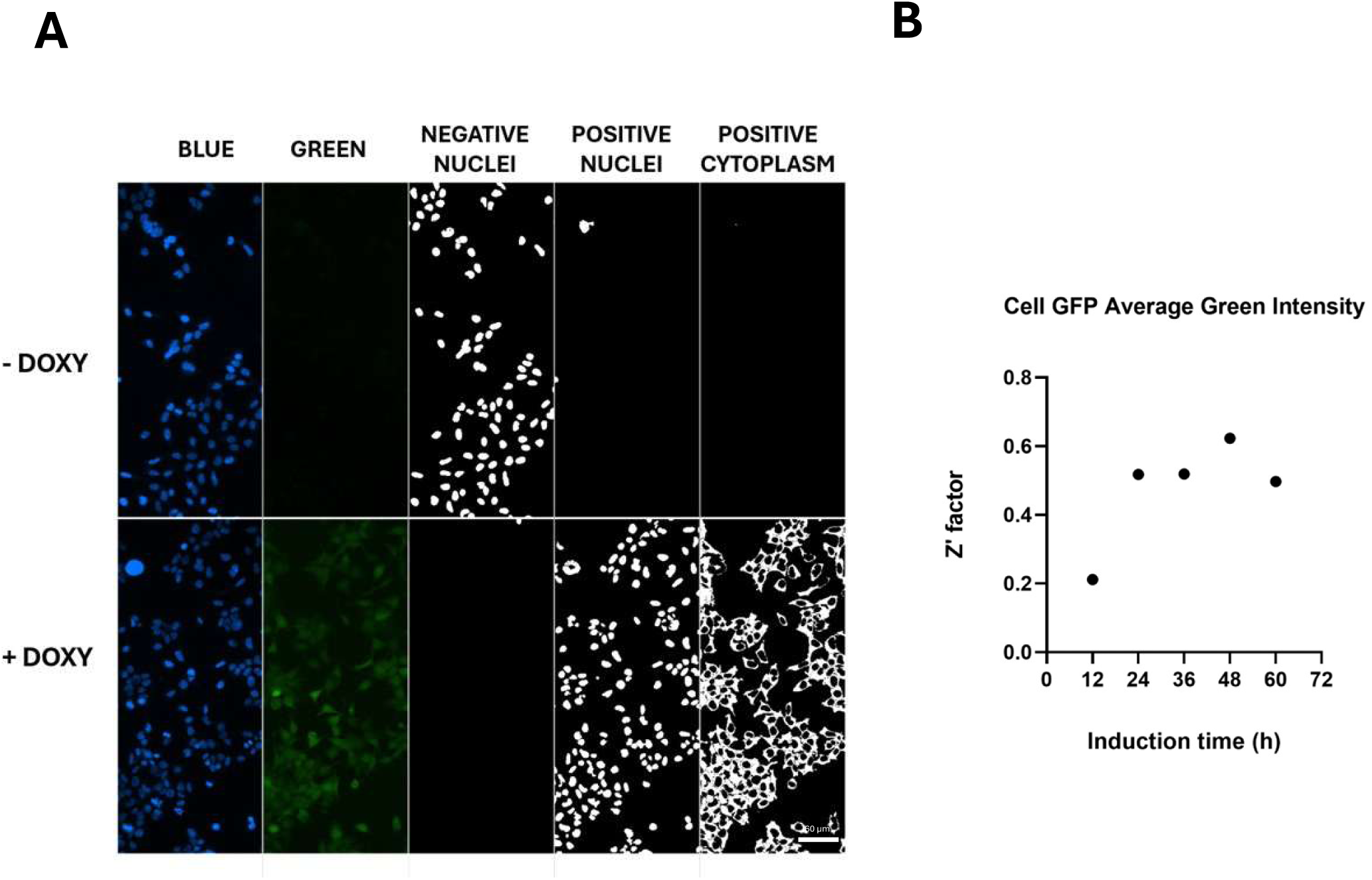
Image analysis pipeline and Z′-factor time-course analysis. (A) Representative images illustrating the automated single-cell segmentation pipeline applied in MetaXpress software for sfGFP signal quantification, shown for non-induced (−Doxy) and doxycycline-induced (+Doxy) conditions. From left to right: raw Hoechst channel (Blue, 405 nm); raw sfGFP channel (Green, 488 nm); nuclear segmentation mask identifying GFP-negative nuclei (Negative Nuclei, white outlines on Hoechst signal); GFP-positive nuclei identified by sfGFP co-localization (Positive Nuclei); and expanded cytoplasmic mask used for per-cell average sfGFP intensity extraction (Positive Cytoplasm). In uninduced cells, no cytoplasmic sfGFP signal is detected and no positive cytoplasm mask is generated. Upon doxycycline induction, the cytoplasmic mask correctly identifies and segments GFP-positive cells, confirming that sfGFP signal is diffusely cytoplasmic and accurately captured by the analysis pipeline. (B) Z′-factor analysis of clone #4 over a 60-hour doxycycline induction time course, calculated from per-cell average sfGFP intensities extracted by the MetaXpress segmentation pipeline described in (A). The Z′-factor increases progressively from 0.21 at 12 hours, rising above 0.5 by 24 hours and peaking at 0.62 at 48 hours before declining slightly at 60 hours. Z′-factor values above 0.4 and 0.5 are considered acceptable and excellent thresholds for cell-based HTS assays, respectively. On the basis of these results, 24 hours was selected as the standard induction time for all subsequent screening experiments, providing robust assay separation while minimizing total assay duration.

We implemented the screening workflow over three days on 384-well poly-D-lysine-coated plates (Figure 9). Cells were seeded at 1,800 per well on day 0. Compounds were dispensed acoustically at 3 µM on day 1 with DMSO kept below 0.1% (v/v), and doxy was added 1 h later to initiate expression. Cells were fixed, stained with Hoechst and imaged 24 h after induction. Each plate carried four control columns, two uninduced and two induced vehicle columns, enabling a Z′-factor to be computed for every plate throughout the campaign. Across the whole assay, global quality metrics met all reference thresholds, with a coefficient of variation of 11.4%, a Z′-factor of 0.56, a signal window of 4.94 and an assay variability ratio of 0.44 (Table 4).

**Figure 9.**
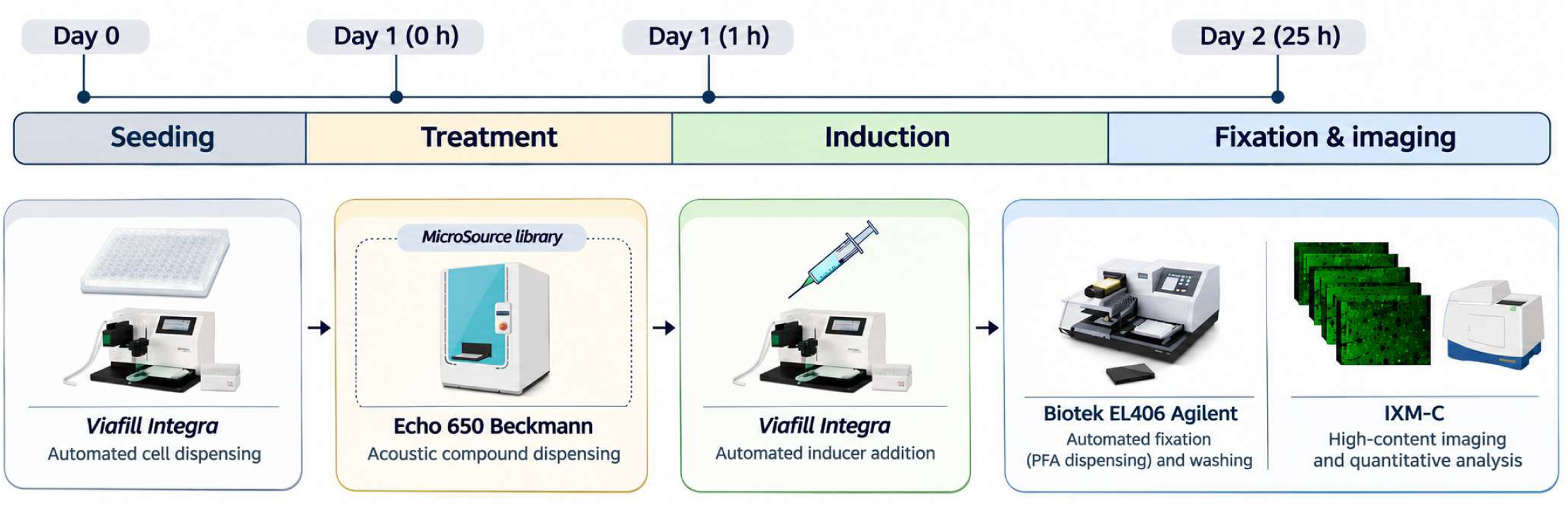
Schematic of the automated high-content screening workflow for the identification of ASYN modulators. The timeline illustrates the four sequential steps of the assay. On Day 0, poly-D-lysine-coated 384-well plates were seeded at 1,800 cells per well using an Integra Viafill automated liquid dispenser. On Day 1 (0 h), compounds were dispensed at a final concentration of 3 µM using an Echo 650 acoustic liquid handler (Beckman Coulter), maintaining DMSO below 0.1% (v/v). One hour later (Day 1, 1 h), doxycycline was added at 1 µg/mL using the Viafill dispenser to initiate ASYN-GFP_11_ expression. On Day 2 (25 h post-compound addition), cells were fixed with 4% paraformaldehyde using a BioTek EL406 Washer Dispenser (Agilent), stained with Hoechst 33342 for nuclear visualization, and imaged on the ImageXpress Micro Confocal system (IXM-C; Molecular Devices) for high-content fluorescence quantification.

**Table 4.**
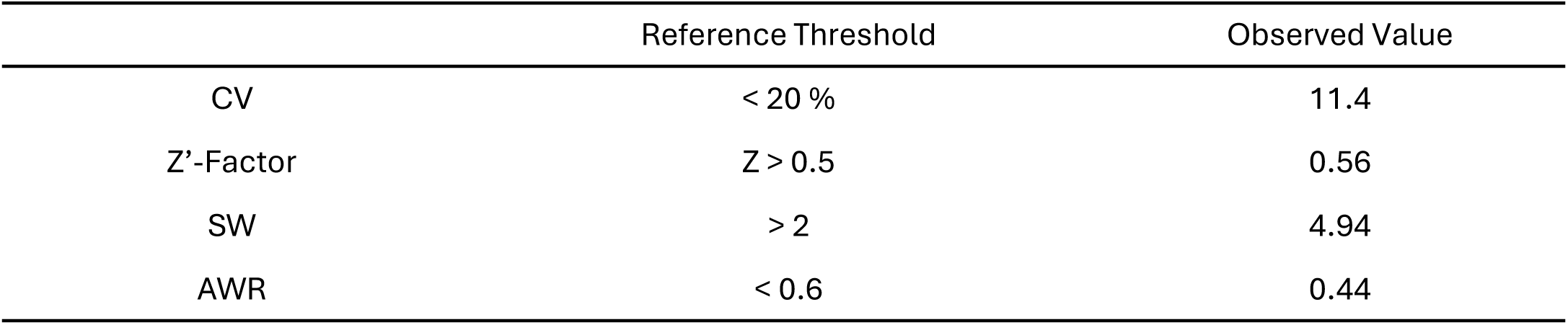
Assay quality metrics. Global assay performance parameters calculated from the induced (Doxy+) and non-induced (Doxy−) DMSO control populations across all 14 screening plates. CV, coefficient of variation; Z′-factor, assay separation index; SW, signal-to-window ratio; AVR, assay variability ratio. All parameters met their respective reference thresholds, confirming sustained assay robustness throughout the primary screening campaign.

### Pharmacological screening identifies compounds that reduce α-synuclein

We used the LIPS-ASYN assay to screen the MicroSource Spectrum Collection, comprising ∼2,000 approved drugs, natural products and molecules at preclinical stages, in duplicate across 14 plates. Per-plate Z′-factors ranged from 0.41 to 0.70 with a mean of 0.56, all above the ideal threshold for a valid cell-based assay, confirming that performance was sustained throughout the campaign (Figure 10A).

**Figure 10.**
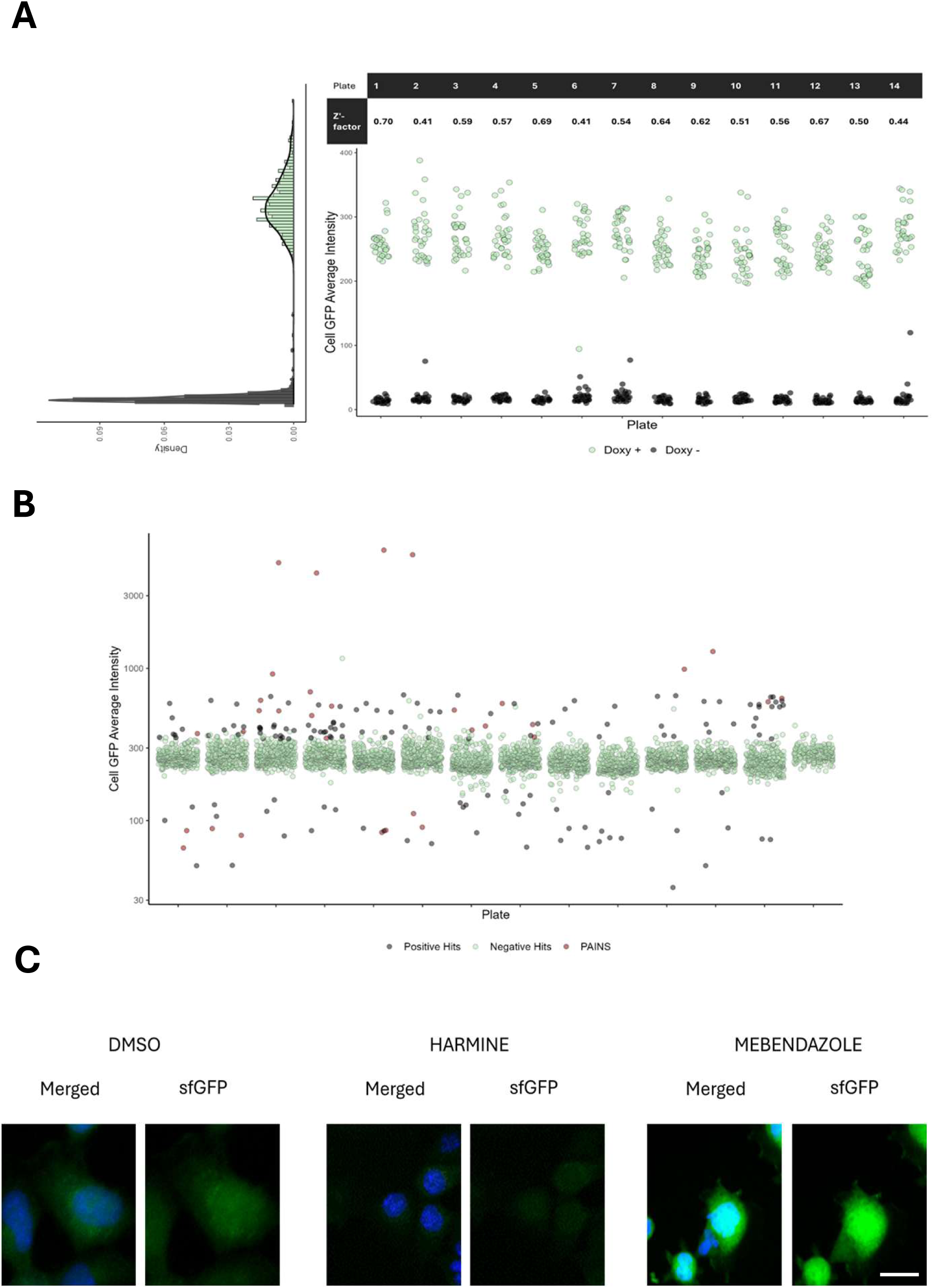
Primary high-content screening of the LIPS-ASYN compound library. (A) Per-plate quality control assessment across the 14 screening plates. For each plate, cell GFP average intensity values are shown for induced (Doxy+, light green circles) and non-induced (Doxy−, dark circles) DMSO control wells. The Z′-factor calculated for each plate is reported in the header table. Z′-factor values ranged from 0.41 to 0.70 across the campaign (mean Z′ = 0.56), all exceeding the minimum threshold of 0.4 required for a valid cell-based assay, confirming sustained assay robustness and reproducibility throughout the screening campaign. (B) Scatter plot of per-cell average sfGFP intensity for all 2,000 compounds screened across 14 plates, displayed on a logarithmic scale. Each data point represents one compound in one replicate well. Light green circles indicate compounds within the interquartile range (IQR) of the Doxy+ control distribution. Dark grey circles indicate confirmed hits whose normalized sfGFP intensity fell below Q1 − 1.5 × IQR (negative hits, sfGFP reducers) or exceeded Q3 + 1.5 × IQR (positive hits, sfGFP enhancers) in both technical replicates. Red circles indicate compounds subsequently identified as Pan-Assay Interference Compounds (PAINS) and excluded from further analysis. Ninety initial hits were identified by IQR-based outlier analysis. Following PAINS filtering using ZINC15 and SwissADME, 72 confirmed hits were retained, comprising 25 sfGFP reducers and 48 sfGFP enhancers. (C) Representative high-content fluorescence images illustrating three phenotypic categories observed in the primary screen. For each condition, merged (Hoechst, blue, 405 nm; sfGFP, green, 488 nm) and sfGFP-only channel images are shown. DMSO-treated cells (vehicle control, Doxy+) display robust cytoplasmic sfGFP fluorescence reflecting baseline ASYN-GFP_11_ expression. Harmine-treated cells show a marked reduction in sfGFP signal relative to DMSO control, representative of the top-ranked sfGFP reducer identified in the screen. Mebendazole-treated cells show an increase in sfGFP signal relative to DMSO control, representative of the sfGFP enhancer phenotype. Images were acquired on the ImageXpress Micro Confocal system (IXM-C) in widefield mode using a 20× objective.

We defined hits by an interquartile-range outlier criterion applied to per-cell superfolder GFP intensity normalized to the induced vehicle control, requiring the effect to be reproduced in both technical replicates (Figure 10B). This analysis returned 90 primary hits. Filtering against known pan-assay interference compounds (PAINS) using ZINC15 and SwissADME^17–19^ removed 18 molecules with established propensity for autofluorescence, redox cycling or covalent reactivity (Table S4), leaving 72 confirmed hits. Among these, 25 compounds reduced the signal and 47 increased it. The complete lists are reported in Tables S1-S3. Representative images illustrate the three phenotypic classes observed: robust cytoplasmic fluorescence in vehicle-treated cells, a marked loss of signal in cells treated with harmine, and an increase in cells treated with mebendazole (Figure 10C). Given that the therapeutic rationale in synucleinopathies is to lower rather than raise ASYN, we focused subsequent analysis exclusively on the 25 suppressors. Conversely, the enhancers are reported for reference but were not pursued here. We ranked suppressors by normalized signal and filtered for a normalized cell count of at least 50% of vehicle control at 3 µM, used as a proxy for absence of overt cytotoxicity (Table 5). This criterion was informative as many of the strongest apparent reducers, including the cardiac glycosides digitoxin, convallatoxin, peruvoside, proscillaridin, ouabain and digoxin, the protein synthesis inhibitors anisomycin and cycloheximide, and the cytotoxic natural products celastrol, gambogic acid and tomatine, reduced cell number to between 10% and 44% of control and were therefore deprioritized as likely consequences of generalized toxicity. Five compounds combined a substantial loss of fluorescence with preserved cell number: harmine, gedunin, phenoxybenzamine hydrochloride, erysolin and helenine (Figure 11). We excluded 7-desacetoxy-6,7-dehydrogedunin, which also met both criteria, as a structural derivative of gedunin, which was retained as the representative of that chemical class. Notably, the cardiac glycosides recovered here as potent but cytotoxic reducers are the same class previously identified as suppressors of PrP ^20^. Their reappearance in a screen conducted against an unrelated target in a different compartment indicates that their effect on protein levels is broad rather than target-specific, and underscores the value of the cell-count filter in distinguishing selective modulators from compounds acting on global cellular viability or protein synthesis.

**Figure 11.**
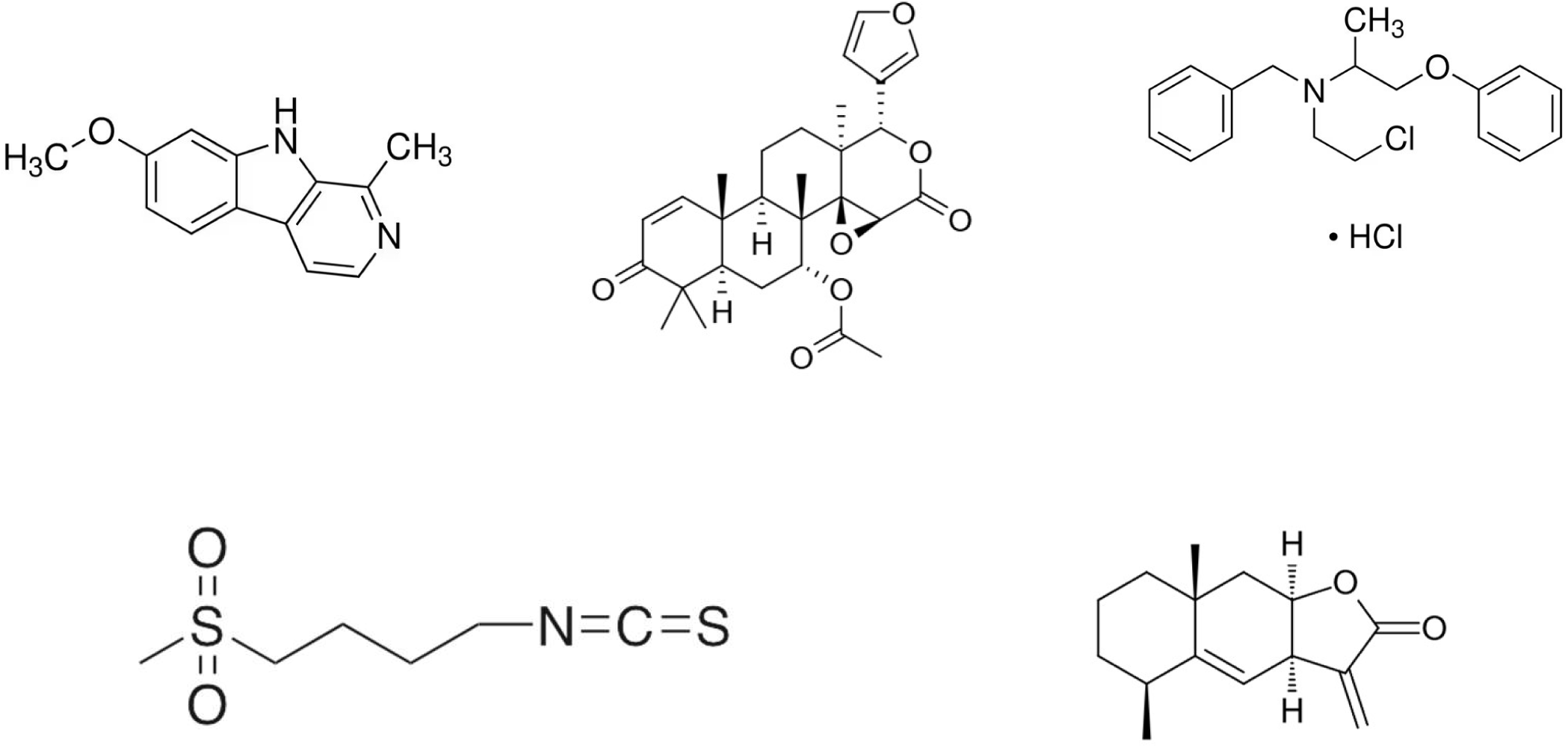
Chemical structures of the five sfGFP reducers selected for dose-response characterization. Top row: harmine, gedunin, and phenoxybenzamine hydrochloride (left to right). Bottom row: erysolin and helenine. Compounds were selected from the primary LIPS-ASYN screen hit list on the basis of two criteria: a normalised cell count ≥ 50% of the DMSO control, indicating absence of overt cytotoxicity at the screening concentration (3 µM), and a substantial reduction in sfGFP signal relative to the induced vehicle control (Table 5). 7-Desacetoxy-6,7-dehydrogedunin, which ranked among the top hits by these criteria, was excluded as it is a structural derivative of gedunin, which was retained as the representative compound of that chemical class. The complete list of confirmed sfGFP reducers identified in the primary screen is reported in Supplementary Table 1. The five selected compounds were subjected to full dose-response characterization by high-content imaging on the IXM platform, western blot quantification of total α-synuclein protein, and resazurin metabolic viability assay. Chemical structures were retrieved from PubChem and drawn using ChemDraw.

**Table 5.**
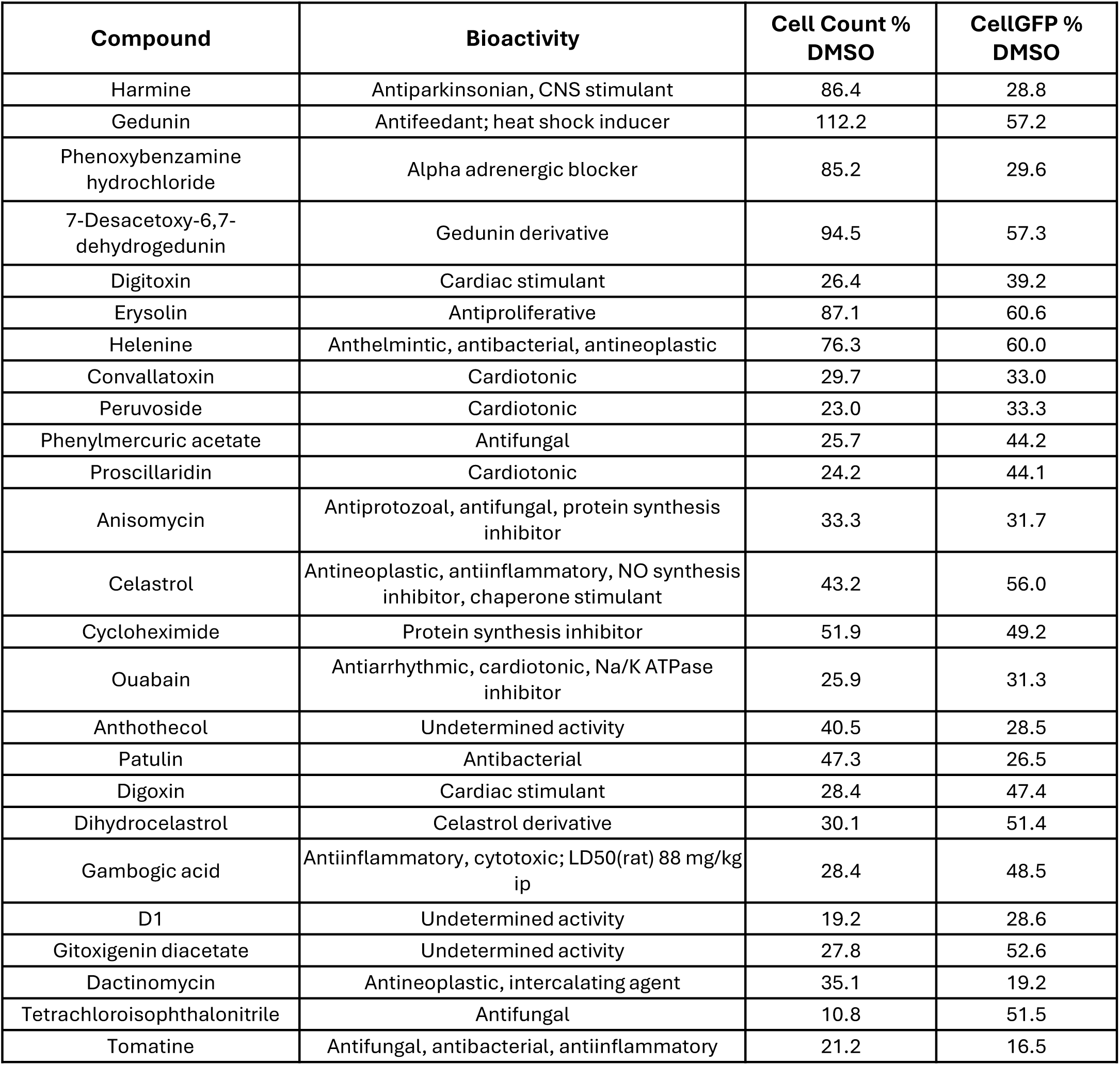
Ranked list of sfGFP reducers identified in the primary LIPS-ASYN screen. Complete list of the 25 compounds producing a significant reduction in sfGFP signal in both technical replicates of the primary screen, after removal of Pan-Assay Interference Compounds (PAINS). Compounds are ranked by CellGFP % DMSO (ascending), reflecting the degree of sfGFP signal reduction relative to the induced DMSO control. Cell Count % DMSO reports the normalised cell number at the screening concentration (3 µM) relative to the DMSO control, used as a proxy for cytotoxicity. Compounds highlighted in the upper portion of the table (Cell Count ≥ 50% DMSO) were considered viable hits and prioritised for dose-response characterisation. Values represent the mean of two technical replicates.

| **Compound** | **Bioactivity** | **Cell Count % DMSO** | **CellGFP % DMSO** |
|---|---|---|---|
| Harmine | Antiparkinsonian, CNS stimulant | 86.4 | 28.8 |
| Gedunin | Antifeedant; heat shock inducer | 112.2 | 57.2 |
| Phenoxybenzamine hydrochloride | Alpha adrenergic blocker | 85.2 | 29.6 |
| 7-Desacetoxy-6,7-dehydrogedunin | Gedunin derivative | 94.5 | 57.3 |
| Digitoxin | Cardiac stimulant | 26.4 | 39.2 |
| Erysolin | Antiproliferative | 87.1 | 60.6 |
| Helenine | Anthelmintic, antibacterial, antineoplastic | 76.3 | 60.0 |
| Convallatoxin | Cardiotonic | 29.7 | 33.0 |
| Peruvoside | Cardiotonic | 23.0 | 33.3 |
| Phenylmercuric acetate | Antifungal | 25.7 | 44.2 |
| Proscillaridin | Cardiotonic | 24.2 | 44.1 |
| Anisomycin | Antiprotozoal, antifungal, protein synthesis inhibitor | 33.3 | 31.7 |
| Celastrol | Antineoplastic, antiinflammatory, NO synthesis inhibitor, chaperone stimulant | 43.2 | 56.0 |
| Cycloheximide | Protein synthesis inhibitor | 51.9 | 49.2 |
| Ouabain | Antiarrhythmic, cardiotonic, Na/K ATPase inhibitor | 25.9 | 31.3 |
| Anthothecol | Undetermined activity | 40.5 | 28.5 |
| Patulin | Antibacterial | 47.3 | 26.5 |
| Digoxin | Cardiac stimulant | 28.4 | 47.4 |
| Dihydrocelastrol | Celastrol derivative | 30.1 | 51.4 |
| Gambogic acid | Antiinflammatory, cytotoxic; LD50(rat) 88 mg/kg ip | 28.4 | 48.5 |
| D1 | Undetermined activity | 19.2 | 28.6 |
| Gitoxigenin diacetate | Undetermined activity | 27.8 | 52.6 |
| Dactinomycin | Antineoplastic, intercalating agent | 35.1 | 19.2 |
| Tetrachloroisophthalonitrile | Antifungal | 10.8 | 51.5 |
| Tomatine | Antifungal, antibacterial, antiinflammatory | 21.2 | 16.5 |

### Dose-response characterization of the selected reducers

We profiled the five prioritized compounds across an eight-point half-log series from 0.003 to 10 µM in triplicate, using three orthogonal readouts: high-content imaging of the reconstituted fluorescence with a cell-count co-fit for cytotoxicity, western blot quantification of total ASYN, and a resazurin metabolic viability assay (Table 6). Gedunin, a limonoid and known heat-shock response inducer ^21^, gave the most internally consistent profile (Figure 12). Cytoplasmic fluorescence declined progressively with concentration, yielding an imaging EC₅₀ of 2.26 µM (R² = 0.94), while the cell-count co-fit did not reach 50% cytotoxicity within the tested range. Resazurin viability remained at 65% at the top dose, arguing against a purely cytotoxic mechanism, and western blotting showed a decline in total ASYN from 89% of control at 0.003 µM to 26% at 10 µM, giving a protein-level ED₅₀ of 1.85 µM. The close agreement between the imaging and biochemical estimates provides the clearest evidence in the panel that the fluorescent readout tracks genuine changes in protein abundance. Harmine, a β-carboline alkaloid with reported antiparkinsonian and CNS-stimulant activity ^22,23^, was the most potent compound tested, with an imaging EC₅₀ of 0.81 µM (R² = 0.98), and showed the widest separation between its potency and cytotoxicity curves, identifying it as the most selective reducer of the panel (Figure 13). Because harmine is a controlled substance in Italy and only a restricted supply was available under permit, it could not be taken forward to western blot or resazurin validation, and its characterization rests on imaging alone.

**Figure 12.**
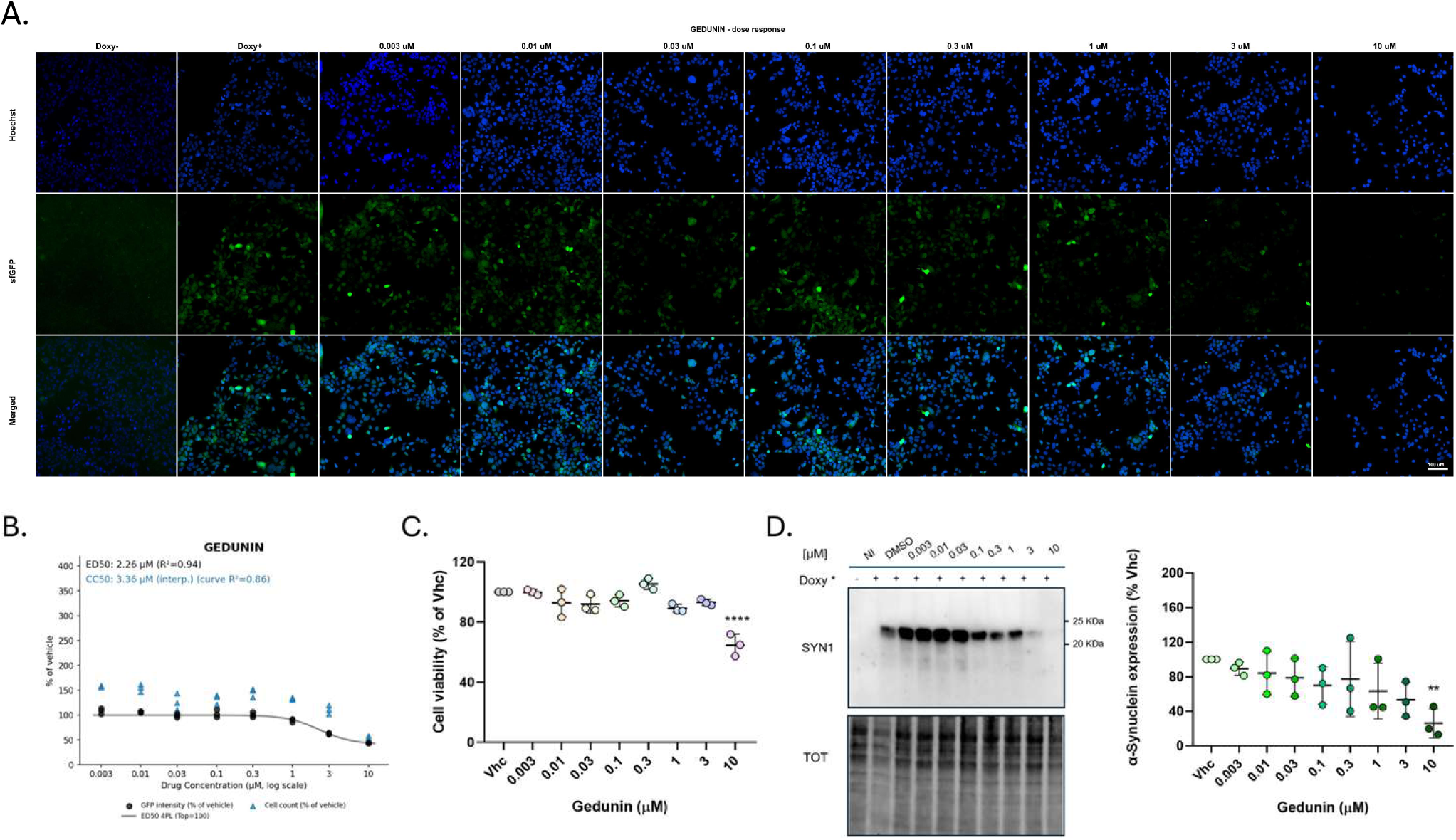
Dose-response characterization of gedunin in the LIPS-ASYN model. (A) Representative high-content images of clone #4 across the eight-point half-log dilution series (0.003-10 µM), together with the DMSO (Doxy−/Doxy+) control columns, shown as merged Hoechst (405 nm, blue) and reconstituted sfGFP (488 nm, green) channels. Cytoplasmic sfGFP intensity decreases progressively with increasing gedunin concentration. (B) Four-parameter logistic (4PL) fit of the per-cell average sfGFP intensity (ASYN signal; EC_50_ = 2.26 µM, R2 = 0.94) with the imaging-derived cell-count viability co-fit, which did not reach 50% cytotoxicity within the tested range (CC50 > 10 µM; n = 8). (C) Orthogonal resazurin viability assay (IC_50_). Viability remained at 65% at the top dose, arguing against a purely cytotoxic effect. (D) Representative total-α-synuclein western blot (anti-α-synuclein, Syn-1) with the corresponding total-protein loading control. Band-intensity quantification (left) declined monotonically from 89% at 0.003 µM to 26% at 10 µM, giving a protein-level EC_50_ of 1.85 µM (wet). The viability co-fit did not reach 50% (LD_50_ > 10 µM). These data provide the clearest concordance between the imaging and protein-level readouts across the panel.

**Figure 13.**
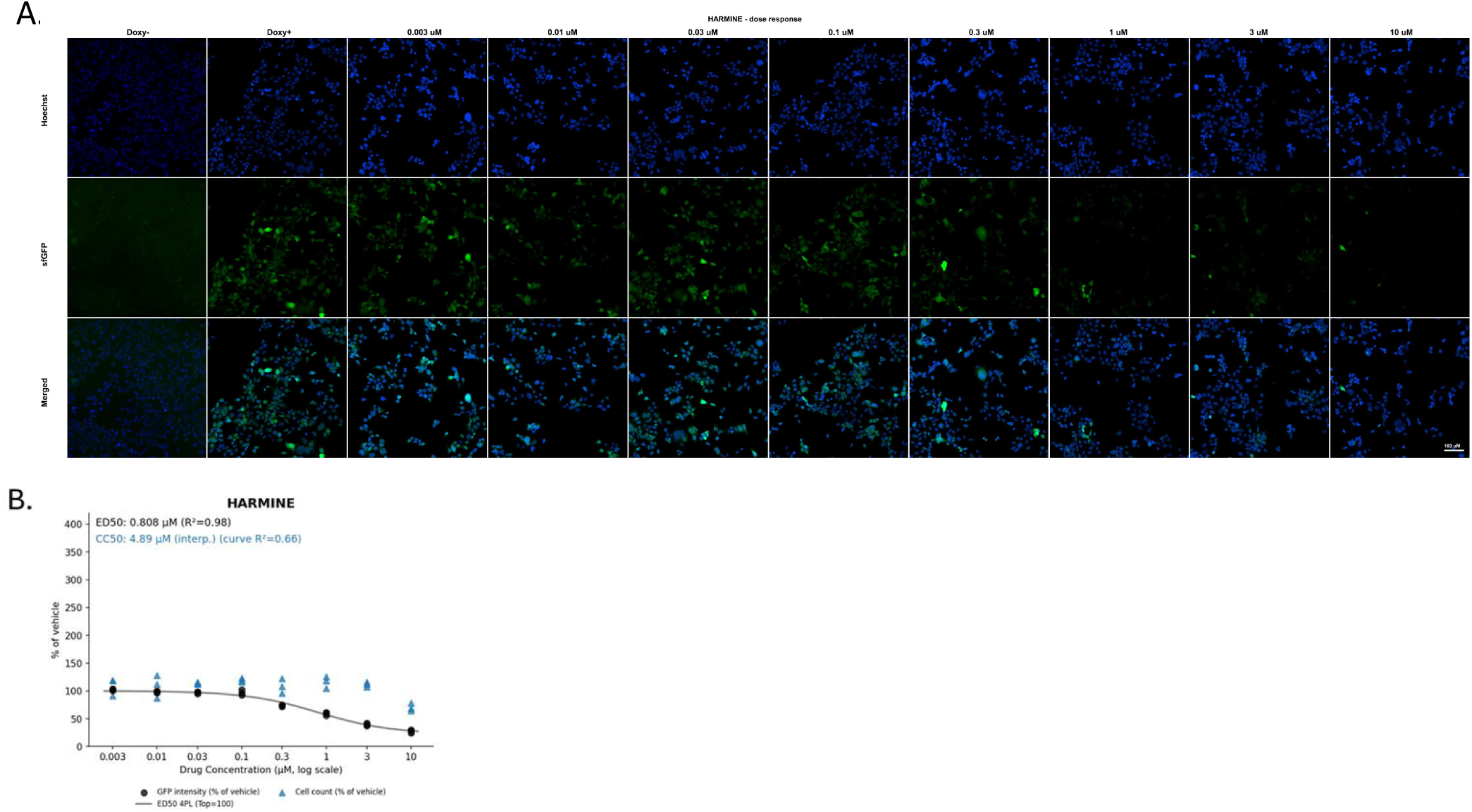
Dose-response characterization of harmine in the LIPS-ASYN model. (A) Representative high-content images of clone #4 across the eight-point half-log dilution series (0.003-10 µM) with the DMSO (Doxy−/Doxy+) control columns, shown as merged Hoechst (405 nm, blue) and sfGFP (488 nm, green) channels. Cytoplasmic sfGFP intensity is reduced in a concentration-dependent manner. (B) Four-parameter logistic (4PL) fit of the per-cell average sfGFP intensity (ASYN signal; EC_50_ = 0.81 µM, R2 = 0.98) with the imaging-derived cell-count viability co-fit, which did not reach 50% cytotoxicity within the tested range (CC50 > 10 µM; n = 8). The wide separation between the potency and cytotoxicity curves identifies harmine as the most potent and selective reducer of the panel. Owing to the restricted supply available under the neurostimulant permit, harmine was profiled by high-content imaging only, so no resazurin (C) or western blot (D) validation could be performed for this compound.

**Table 6.** Dose-response characterisation of the five sfGFP reducers selected for multi-assay validation in the LIPS-ASYN model. Summary of potency and cytotoxicity estimates derived from three orthogonal readouts for each compound tested across an eight-point half-log concentration series (0.003–10 µM, triplicate wells per concentration). Imaging (IXM) EC₅₀ values were derived by four-parameter logistic (4PL) fitting of per-cell average sfGFP intensity normalised to the induced DMSO control; CC₅₀ values were derived from the cell-count co-fit of the same 4PL model. Western blot ED₅₀ and LD₅₀ values were derived by 4PL fitting of total α-synuclein band intensity, normalised to total protein loading and expressed as percentage of vehicle control. Resazurin data are reported as the percentage cell viability retained at the top tested concentration (10 µM), normalised to the induced DMSO control. Numbers in parentheses are the R² goodness-of-fit for the corresponding estimate. ψ value obtained by log-linear interpolation between the two adjacent concentrations bracketing the half-maximal response; n.r., 50% effect not reached within the tested concentration range (>10 µM); n.t., not tested (harmine was not available for western blot and resazurin assays due to regulatory restrictions on its use as a controlled substance in Italy).

|  | **Imaging (IXM)** |  | **Resazurin** | **Western blot** |  |
| **Compound** | **EC**<sub>50</sub> **(µM)** | **CC**<sub>50</sub> **(µM)** | **viab. @10 µM (%)** | **ED**<sub>50</sub> **(µM)** | **LD**<sub>50</sub> **(µM)** |
|---|---|---|---|---|---|
| Harmine | 0.81 (0.98) | n.r. | n.t. | n.t. | n.t. |
| Gedunin | 2.26 (0.94) | n.r. | 65 | 1.85<sup>***ψ***</sup> (0.42) | n.r. |
| Erysolin | 3.03 (0.93) | n.r. | 49 | 0.20<sup>***ψ***</sup> (0.41) | 9.71<sup>***ψ***</sup> |
| Helenine | 3.99 (0.73) | n.r. | 35 | 3.88<sup>***ψ***</sup> (0.27) | 6.26<sup>***ψ***</sup> |
| Phenoxybenzamine·HCl | 4.45<sup>***ψ***</sup> (0.95) | n.r. | 57.6 | 1.14 (0.78) | n.r. |

Phenoxybenzamine hydrochloride, an irreversible α-adrenergic antagonist, reduced the fluorescent signal with an EC₅₀ of 4.45 µM and no cytotoxicity in the imaging co-fit, retaining 57.6% viability at the top dose (Figure 14). Its protein-level behavior was more complex. Total ASYN rose modestly at low-to-intermediate concentrations, reaching 118%-127% of control between 0.01 and 0.1 µM, before collapsing to near background at the two highest doses (9.8% at 3 µM and 0.4% at 10 µM), yielding an interpolated ED₅₀ of 1.14 µM with a poorer fit (R² = 0.78). As resazurin viability was largely preserved at the top dose, this near-total loss of signal is more consistent with active clearance of ASYN than with cell death, although the biphasic profile indicates a mechanism that is not a simple monotonic suppression of expression. Alantolactone (helenine) and erysolin, both reactive natural products, reduced fluorescence with imaging EC₅₀ values of 3.99 µM and 3.03 µM, respectively, and in neither case did the imaging-derived cell count reach a 50% reduction within the tested range (Figures S4 and S5). The orthogonal resazurin assay, however, was discordant: viability at the top dose fell to 35% for alantolactone and 49% for erysolin, both significantly below the vehicle control, so for these two compounds the loss of fluorescent signal cannot be decoupled from cytotoxicity. Their protein-level data were correspondingly inconsistent, with alantolactone giving an interpolated ED₅₀ of 3.88 µM against an LD₅₀ of 6.26 µM, placing its apparent activity close to its toxicity, and erysolin an interpolated ED₅₀ of 0.20 µM that is difficult to reconcile with its imaging potency. Alantolactone carries an α-methylene-γ-butyrolactone and erysolin an isothiocyanate, both strongly electrophilic groups that alkylate cellular thiols with little selectivity, which offers a plausible basis for this behavior. Resolving whether either modulates ASYN within a non-toxic window would require a narrower, lower concentration range, and neither was pursued further.

**Figure 14.**
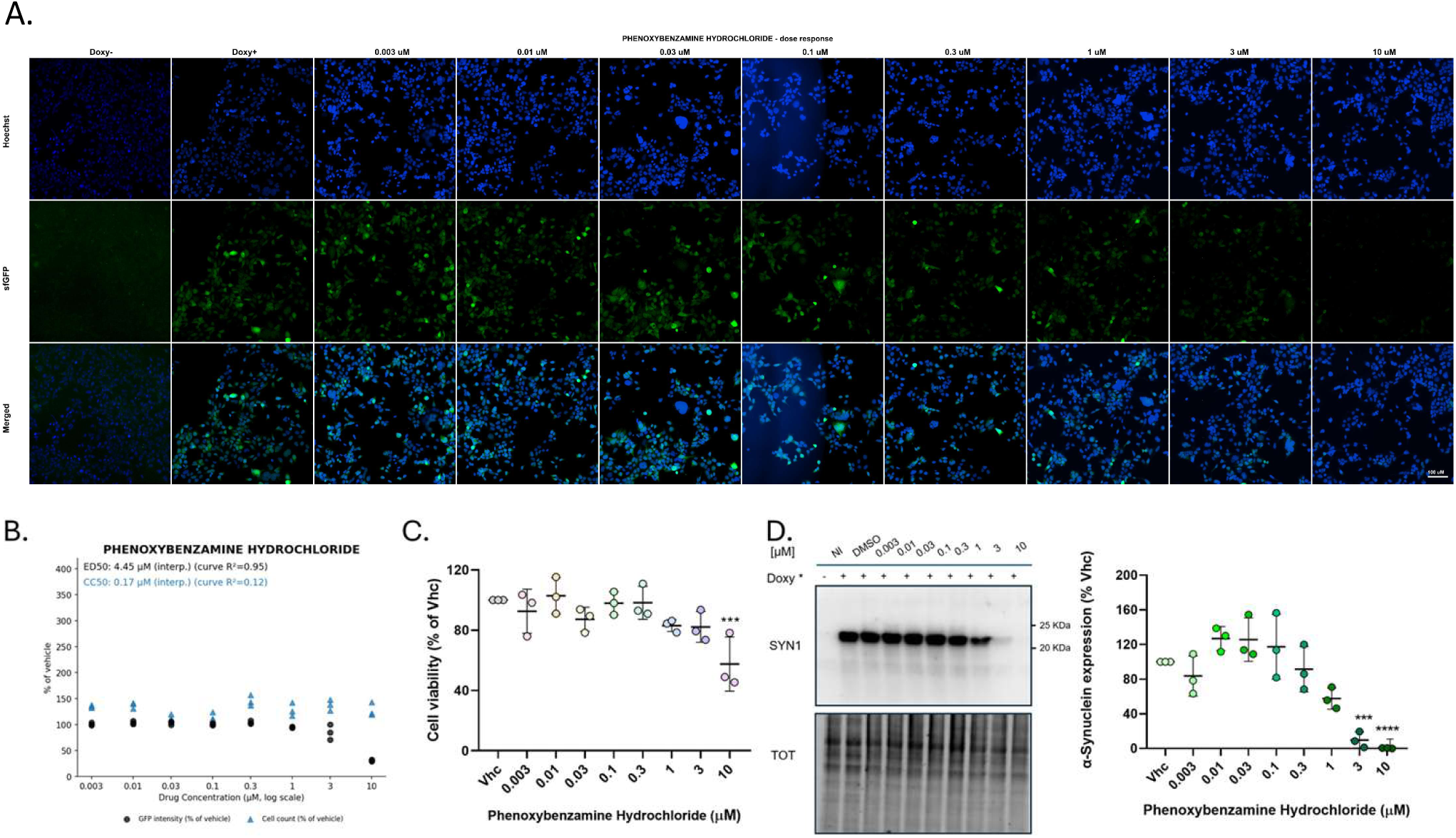
Dose-response characterization of phenoxybenzamine hydrochloride in the LIPS-ASYN model. (A) Representative high-content images of clone #4 across the eight-point half-log dilution series (0.003-10 µM) with the DMSO (Doxy−/Doxy+) control columns, shown as merged Hoechst (405 nm, blue) and sfGFP (488 nm, green) channels. (B) Interpolated fit of the per-cell average sfGFP intensity (ASYN signal; EC_50_ = 4.45 µM, R2 = 0.95) with the imaging-derived cell-count viability co-fit, which did not reach 50% cytotoxicity within the tested range (CC50 > 10 µM; n = 8). (C) Orthogonal resazurin viability assay (IC_50_). Viability at the top dose was only reduced to 57.6%. (D) Representative total-α-synuclein western blot (anti-α-synuclein, Syn-1) with the corresponding total-protein loading control. Band-intensity quantification (left) followed a biphasic profile, rising at low-to-mid doses (118-127% at 0.01-0.1 µM) before collapsing to near background (9.8% at 3 µM, 0.4% at 10 µM), yielding a protein-level EC_50_ of 1.14 µM (wet, 4PL, R2 = 0.78). The viability co-fit did not reach 50% (LD_50_ > 10 µM). As resazurin viability is largely preserved at the top dose, the near-total loss of signal is more consistent with an active ASYN-clearing effect than with cell death.

### Gedunin reduces endogenous α-synuclein in SK-MEL-5 cells

To establish that the effects observed were not an artifact of the reporter system, we tested the two most promising compounds against endogenous ASYN in SK-MEL-5 melanoma cells, a line that expresses detectable levels of the native protein and shares no component of the LIPS-ASYN construct. Gedunin produced a progressive, dose-dependent reduction in endogenous ASYN at 48 and 72 h at both 3 µM and 10 µM, with no appreciable change at 24 h (Figures 15A and 15B). The reduction was statistically significant at 48 h for both 3 µM (p = 0.022) and 10 µM (p = 0.008), and at 72 h for 10 µM (p = 0.013). Cell viability remained above 80% under all conditions and at all time points (Figure 15C), confirming that the loss of protein is not attributable to cytotoxicity. The requirement for 48 h of exposure is consistent with the time-dependent mechanism inferred in the LIPS-ASYN model and suggests an effect on protein turnover or synthesis rather than an acute perturbation. Phenoxybenzamine hydrochloride, by contrast, produced no statistically significant reduction in endogenous ASYN at any concentration or time point, with high inter-replicate variability and no consistent dose-dependent trend, despite viability likewise remaining above 80% (Figure S6). Its potent apparent activity in the reporter line therefore did not translate to the endogenous protein, illustrating both the value of orthogonal validation and the risk of advancing hits on the basis of a single readout. In summary, among the compounds identified in our screen, gedunin reduced ASYN consistently across the reporter assay, total protein quantification and the endogenous context.

**Figure 15.**
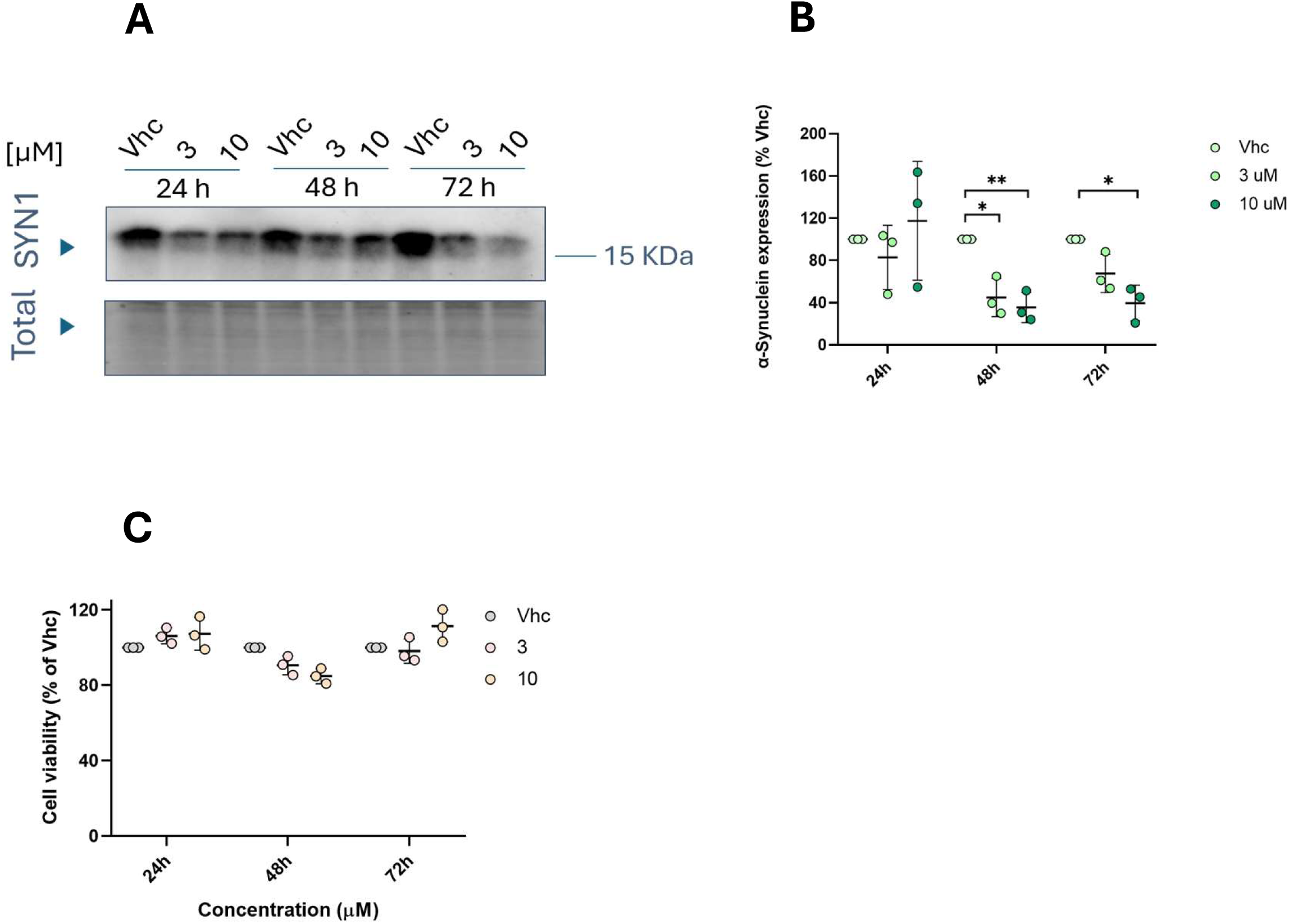
Effect of gedunin on endogenous α-synuclein levels in SK-MEL-5 cells. (A) Western blot analysis of endogenous α-synuclein levels in SK-MEL-5 cells treated with gedunin at 3 µM and 10 µM for 24, 48, and 72 hours. Cells were lysed and analyzed by western blot using the anti-α-synuclein antibody Syn-1 (BD Biosciences, 610787; 1:1,000). Total protein loading was assessed by Stain-Free UV detection (bottom panel). A progressive, dose-dependent reduction in α-synuclein protein levels is observed at 48 and 72 hours at both concentrations tested, with no marked reduction at 24 hours, consistent with the time-dependent mechanism of action observed in the LIPS-ASYN model. (B) Densitometric quantification of α-synuclein band intensity from three independent biological replicates, normalized to total protein loading and expressed as percentage of vehicle control (Vhc). Statistical analysis was performed by two-way ANOVA with Dunnett’s post-hoc test comparing each treatment group to the vehicle control at each timepoint. A significant reduction in α-synuclein expression was observed at 48 hours for both 3 µM (p = 0.022, *) and 10 µM (p = 0.008, **), and at 72 hours for 10 µM (p = 0.013,*). No significant difference was detected at 24 hours for either concentration. Data are expressed as mean ± SD (n = 3 biological replicates). (C) Cell viability of SK-MEL-5 cells treated with gedunin at 3 µM and 10 µM for 24, 48, and 72 hours, assessed by resazurin metabolic viability assay and expressed as percentage of vehicle control (Vhc). Cell viability remained above 80% at all conditions and timepoints tested, confirming that the reduction in endogenous α-synuclein levels observed upon gedunin treatment is not attributable to cytotoxicity. Data are expressed as mean ± SD (n = 3 biological replicates).

## DISCUSSION

We describe LIPS-ASYN, a split-GFP complementation assay that reports directly on the amount of newly synthesized ASYN in the cytosol of living cells and is compatible with automated high-content screening. Applying it to a library of 2,000 pharmacologically active compounds returned 25 reducers of ASYN, five of which we characterized in dose-response across three orthogonal readouts, with gedunin emerging as a reproducible reducer of both reporter and endogenous protein. Beyond the individual hits, the work establishes that the LIPS architecture, first built for PrP in the ER, transfers without redesign to a cytosolic, intrinsically disordered target. Three features of the assay deserve emphasis. First, its control over expression is essentially complete, as no clone showed detectable ASYN-GFP_11_ in the absence of doxy, background fluorescence in the selected clone was below 1%, and no signal arose at time zero in any imaging experiment. Second, the readout is strictly dependent on the two fragments sharing the cytosol. Cells expressing ASYN-GFP_11_ alone, or together with an ER-restricted GFP_1-10_, produced no fluorescence, which excludes intrinsic fluorescence of either fragment and confirms that complementation reports on ASYN in its physiological compartment. This mirrors, in reverse, the earlier finding that a cytosolic reporter abolishes the LIPS-PrP^ER^ signal, and together the two results indicate that compartment targeting of GFP_1-10_ is what confers subcellular resolution on the platform. Third, the assay performs to screening standard, with a Z′-factor above 0.5 from 24 h onward, a mean of 0.56 across 14 plates, and all four quality metrics within their reference thresholds for the duration of the campaign. The inducible configuration is more than a convenience. Because compounds are added 1 h before doxy, the fluorescent signal integrates protein made during the treatment window rather than reporting on a pre-existing pool, which shifts sensitivity toward mechanisms acting on transcription, translation and early degradation. This is complementary to steady-state measurements and is particularly suited to a protein such as ASYN, whose pathological behavior is governed by the size of the soluble pool available for nucleation. The concordance between imaging EC₅₀ and western blot ED₅₀ for gedunin (2.26 µM and 1.85 µM) provides direct evidence that the fluorescence tracks protein abundance rather than some property of the reporter itself.

Our screen returned 25 reducers and 47 enhancers after removal of PAINS. Although we did not pursue the enhancers here, the precedent from LIPS-PrP^ER^, in which fluorescence-increasing compounds were found to redistribute the reporter to endo-lysosomal compartments, suggests that this class may be informative about ASYN trafficking and merits separate analysis. Among the reducers, the single most instructive observation concerns the compounds that were filtered out. Cardiac glycosides, protein synthesis inhibitors and several cytotoxic natural products produced the strongest apparent reductions in signal while lowering cell number to between 10% and 44% of control. Gedunin, a limonoid from *Azadirachta indica*, is the most compelling hit of the panel. It reduced reporter fluorescence and total ASYN protein with closely matching potencies, retained 65% metabolic viability at the top concentration, and lowered endogenous ASYN in SK-MEL-5 cells at 48 and 72 h while viability remained above 80%. The delay before an effect becomes apparent argues against acute toxicity and points toward an action on protein turnover or synthesis. Gedunin is an established inducer of the heat-shock response and a reported disruptor of HSP90 client protein complexes ^24^, which offers a plausible and testable mechanistic hypothesis lying in the enhanced chaperone-mediated triage of ASYN toward degradation. Harmine was the most potent and apparently most selective reducer identified, with a sub-micromolar EC₅₀ and a wide separation from its cytotoxicity curve. Its characterization was unfortunately incomplete, as regulatory restrictions on its use in Italy prevented biochemical validation. Harmine is nonetheless of considerable interest, being a reversible monoamine oxidase A inhibitor and a DYRK1A inhibitor with documented CNS activity and reported antiparkinsonian effects ^22^. Importantly, the finding that the LIPS system functions in the cytosol as well as in the secretory pathway considerably widens its scope. The design requires only that a target tolerates a 16-residue C-terminal extension and that the complementary fragment can be directed to the compartment of interest, conditions met by a large fraction of the proteins implicated in neurodegeneration, including tau, TDP-43 and huntingtin. Each would yield an assay reporting on nascent protein with subcellular resolution and screening-grade robustness.

In conclusion, LIPS-ASYN provides a direct, scalable and specific readout of cytosolic ASYN abundance, suitable for interrogating compound libraries for protein-lowering activity. By identifying gedunin as a reproducible reducer of both reporter and endogenous ASYN, and by extending the platform across cellular compartments, this work supplies both a candidate chemical starting point and a method applicable to a wide range of aggregation-prone proteins in neurodegenerative diseases.

### Limitations of the study

Several limitations qualify these findings. The assay is built on an overexpression system in HEK293 cells, a non-neuronal line, and reports on a C-terminally tagged ASYN rather than the native protein. Although the endogenous validation in SK-MEL-5 cells partially addresses this, neither model reproduces the dopaminergic environment in which synucleinopathy develops. No counter-screen against an unrelated cytosolic protein was performed, so the selectivity of the reported hits is unknown. Harmine, the most potent compound identified, could not be validated biochemically because of regulatory restrictions on its supply, and its activity therefore rests on imaging alone. The mechanism by which the confirmed hits lower ASYN has not been determined, and no distinction can yet be drawn between effects on synthesis, degradation and chaperone-mediated triage. All data reported here were generated in vitro, and whether reduction of the soluble ASYN pool translates into reduced aggregation or neuroprotection, and whether brain exposure sufficient for such an effect is attainable, remains to be established in disease-relevant cellular and animal models. However, each of these caveats bears on the identified compounds rather than on the assay itself, which reflects the main scope of the study. Indeed, we aimed at establishing and characterizing a screenable readout of nascent ASYN, and the pilot chemical library employed here served to benchmark its performance under campaign conditions rather than to survey chemical space exhaustively. The hits described should therefore be read as evidence that the platform returns tractable chemical matter, and its application to substantially larger and more diverse libraries, where a sustained Z′-factor and a short induction window matter most, is the natural next step.

## RESOURCE AVAILABILITY

### Lead contact

Requests for further information and resources should be directed to and will be fulfilled by the lead contact, Emiliano Biasini.

### Materials availability

The cell lines and plasmids generated in this study are available from the lead contact upon reasonable request.

### Data and code availability

- All data reported in this paper will be shared by the lead contact upon request.
- This paper does not report original code.
- Any additional information required to reanalyze the data reported in this paper is available from the lead contact upon request.

## ACKNOWLEDGMENTS

This work was supported by grants from Fondazione Telethon (GGP20043, GMR24T2072), the American CJD Foundation and the Italian Association for Prion Encephalopathies (AIENP) to E.B. We acknowledge financial support under the National Recovery and Resilience Plan (NRRP), Mission 4, Component 2, Investment 1.1, Call for tender No. 104 published on 2.2.2022 by the Italian Ministry of University and Research (MUR), funded by the European Union, NextGenerationEU Project Title “Non-canonical small molecule degraders of the prion protein to treat neurodegenerative disorders”, CUP E53D23009460006, Grant Assignment Decree No. 1064 adopted on 18.07.2023 by the Italian Ministry of Ministry of University and Research (MUR). DG was sponsored by a fellowship from the National Recovery and Resilience Plan (NRRP), Mission 4, Component 2, Investment 3.3, Call for tender published on 14/07/2021 by the Italian Ministry of University and Research (MUR), funded by the European Union and co-funded by Sibylla Biotech Spa. Department CIBIO Core Facilities (IRBIO) are supported by the European Regional Development Fund (ERDF) 2014-2020 and 2021-2027.

## AUTHOR CONTRIBUTIONS

Conceptualization, C.V., D.G., and E.B.; methodology, C.V., D.G., I.Z., M.P., V.S., and V.A.; investigation, C.V., D.G., I.Z., N.I., E.N., S.G., and M.P.; formal analysis, C.V., D.G., M.P., and E.B.; resources, I.Z., N.I., E.N., S.G., A.M., P.G., V.S., and V.A.; writing original draft, C.V., D.G., and E.B.; writing review and editing, all authors; supervision, E.B.; funding acquisition, E.B.

## DECLARATION OF GENERATIVE AI AND AI-ASSISTED TECHNOLOGIES

During the preparation of this manuscript, the authors used a generative AI tool to enhance the writing style. All content generated with the assistance of the tool was thoroughly reviewed and edited by the authors, who take full responsibility for the final version of the publication.

## METHODS

### Constructs

Two expression constructs were designed and assembled to establish the LIPS-ASYN system. The first encodes the ASYN-GFP_11_ fusion protein under the control of a doxycycline-inducible CMV promoter bearing two downstream Tet operator sequences (TetO₂), cloned into a Flp-In™ expression vector that enables single-copy, site-specific genomic integration via Flp recombinase-mediated recombination. The GFP_11_ fragment (16 amino acids, corresponding to the eleventh β-strand of superfolder GFP, sfGFP) was appended to the C-terminus of full-length human α-synuclein (residues 1-140) via a short flexible linker (GGGSG), chosen to minimize steric interference with the N-terminal amphipathic domain and the central NAC region of α-synuclein. The vector carries a hygromycin resistance cassette in frame with the Flp Recombination Target (FRT) site, ensuring that only Flp recombinase-mediated site-specific integration into the host genome confers hygromycin resistance. The second construct encodes cytosolic GFP_1-10_, the complementary large fragment of sfGFP comprising the first ten β-strands, under the constitutive EF1α promoter in a lentiviral backbone carrying a puromycin resistance cassette. Unlike the original LIPS-PrP^ER^ design in which GFP_1-10_ was restricted to the ER lumen via a calreticulin N-terminal signal peptide and a C-terminal KDEL retention sequence, the GFP_1-10_ construct carries no subcellular targeting sequences, ensuring constitutive cytosolic co-localization with ASYN-GFP_11_ upon induction. As a spatial specificity control, an ER-targeted GFP_1-10_ variant (ER1-10) was also generated from the same backbone, bearing an N-terminal calreticulin signal peptide and a C-terminal KDEL retention sequence derived from Zeni et al. ^16^. The complete coding DNA sequences of all three constructs are provided in Table 2.

### Cell cultures

HEK293 Flp-In™ T-REx™ cells (Thermo Fisher Scientific, R780-07) were selected as the host line on account of their single defined genomic FRT integration site, their constitutive expression of the tetracycline repressor (TetR) from the T-REx™ cassette, and their negligible endogenous α-synuclein expression. Cells were maintained in a humidified incubator at 37°C with 5% CO₂ in Dulbecco’s Modified Eagle Medium (DMEM; Gibco) supplemented with 10% heat-inactivated Tet-System-approved fetal bovine serum (Tet-free FBS; Euroclone), 1% L-glutamine (Euroclone), 1% non-essential amino acids (Euroclone), and 1% penicillin-streptomycin (Gibco). Cells were passaged every 3-4 days in 100 mm Petri dishes. Selection antibiotics were maintained in all culture media according to the stably integrated constructs: hygromycin (100 µg/mL; Invitrogen) and blasticidin (10 µg/mL; InvivoGen) for cells expressing ASYN-GFP_11_ alone; hygromycin, blasticidin, and puromycin (0.5 µg/mL; InvivoGen) for cells co-expressing ASYN-GFP_11_ and GFP_1-10_^Cyt^ or ER1-10.

### Generation of stable cell lines expressing inducible ASYN-GFP_11_

Stable genomic integration of the ASYN-GFP_11_ construct was achieved by Flp recombinase-mediated site-specific recombination. HEK293 Flp-In™ T-REx™ cells were co-transfected with the ASYN-GFP_11_ expression plasmid and the pOG44 plasmid encoding the Flp recombinase (Thermo Fisher Scientific) at a 1:9 molar ratio using Lipofectamine 2000 (Thermo Fisher Scientific). Transfection complexes were prepared in Opti-MEM (Gibco). Twenty-four hours post-transfection, medium was replaced and cells were allowed to recover for a further 24 hours before selection medium containing hygromycin (100 µg/mL) and blasticidin (10 µg/mL) was applied for two weeks, with medium changes every 2-3 days. Correctly recombined cells lose zeocin resistance and acquire hygromycin resistance. Only double-resistant cells were therefore considered to carry the correctly integrated ASYN-GFP_11_ construct. Two independent HB-resistant pools (A0 and A1) were obtained and characterized by western blotting prior to clonal isolation.

### Lentiviral transduction and generation of LIPS-ASYN clones

GFP_1-10_^Cyt^ was introduced by lentiviral transduction. Lentiviral particles were produced in HEK293T cells by co-transfection of the lentiviral transfer vector, the packaging plasmid psPAX2 (Addgene, #12260), and the envelope plasmid VSV-G (Addgene, #14888) at a 4:3:1 molar ratio using polyethylenimine (PEI; Sigma-Aldrich) in Opti-MEM. Viral supernatants were harvested at 48 h post-transfection, filtered through 0.45 µm low-protein-binding membranes, aliquoted, and stored at −80°C. ASYN-GFP_11_-expressing cells were seeded at approximately 50% confluence in 6-well plates and transduced with viral supernatant supplemented with polybrene (8 µg/mL; Sigma-Aldrich) for 24 h. Successfully transduced cells were selected with puromycin (0.5 µg/mL) added to the existing HB selection medium, establishing triple-antibiotic HBP selection. Following one week of selection, individual clonal lines were isolated by manual colony picking: cells were seeded at a low density of approximately 100 cells per 10 cm dish, and well-separated, morphologically regular colonies were transferred to individual wells of a 96-well plate using a micropipette tip under a stereomicroscope. A total of 40 independent clones were expanded under HBP selection and subjected to downstream characterization. The ER1-10 control line was generated in parallel by lentiviral transduction following the same protocol.

### Cell lysis and protein quantification

Cells were washed once with ice-cold PBS and lysed on ice in NP-40/Triton X-100 lysis buffer (0.5% NP-40, 0.5% Triton X-100, 10 mM Tris-HCl pH 7.4, 150 mM NaCl) supplemented with freshly prepared complete protease inhibitor cocktail (Roche). The volume of lysis buffer was adjusted to cell confluence (typically 30-70 µL per well of a 24-well plate). Lysates were frozen at −20°C, thawed on ice, and cleared by centrifugation at 11,000 rpm for 1 min at 4°C. Total protein concentration was determined by BCA assay (Pierce BCA Protein Assay Kit, Thermo Fisher Scientific) using a BSA standard curve prepared by serial 1:2 dilutions from 512 µg/mL. Absorbance was measured at 560 nm using a Biorad microplate spectrophotometer after incubation at 37°C for 15 min.

### Western blotting

Equal amounts of protein (25-30 µg per lane) were mixed with Laemmli sample buffer supplemented with 100 mM DTT, denatured at 95°C for 8 min, and resolved on Any kD Stain-Free precast gels (Bio-Rad) in Tris-glycine-SDS running buffer. Gels were UV-activated for 2 min to visualize total protein via Stain-Free technology. Proteins were transferred onto PVDF membranes (activated in methanol) using the Trans-Blot Turbo system (Bio-Rad; 1.0 A, 30 min). To improve retention of α-synuclein on the PVDF membrane,which is otherwise poor owing to its small molecular weight and intrinsically disordered nature, membranes were post-transfer fixed with 4% paraformaldehyde (PFA) in PBS for 15 min on each side. Membranes were blocked in 3% BSA in TBS-T (10 mM Tris-HCl pH 7.4, 150 mM NaCl, 0.1% Tween-20) for 30 min at room temperature and incubated overnight at 4°C with primary antibodies. After washing in TBS-T (3 × 5 min), membranes were incubated with HRP-conjugated secondary antibody (1 h, room temperature). Signal was developed with Amersham ECL Prime (Cytiva) or ECL Select (Cytiva) and detected on a ChemiDoc Touch Imaging System (Bio-Rad). Band intensities were quantified with Image Lab (Bio-Rad, version 6.1) and normalized to Stain-Free total protein loading. When sequential detection was required, membranes were stripped with Restore Western Blot Stripping Buffer (Thermo Fisher Scientific) for 15-20 min, re-activated in methanol, and re-blocked.

### Resazurin cell viability assay

Cell viability was assessed using a resazurin-based metabolic assay. Resazurin (7-hydroxy-3H-phenoxazin-3-one 10-oxide) is irreversibly reduced by metabolically active cells from its oxidized, blue, non-fluorescent form to resorufin, a pink, strongly fluorescent product, providing a readout proportional to viable cell number. Cells were seeded in 96-well plates at 20,000 cells per well in 50 µL complete DMEM. The following day, compounds were added at the desired concentrations with DMSO as vehicle. After 1 h pre-treatment, expression was induced with doxycycline (1 µg/mL). At 24 h post-induction, resazurin was added at a final concentration of 44 µM and plates were incubated for 4 h at 37°C. Fluorescence was measured at excitation 570 nm / emission 600 nm on a Varioskan LUX plate reader (Thermo Fisher Scientific). Values were background-subtracted using cell-free blank controls and expressed as percentage of DMSO vehicle control. Each condition was tested in triplicate. To compare vehicle measurements with each compound concentration, statistical significance was assessed by one-way ANOVA with Dunnett’s post-hoc test. To determine the Inhibitory Concentration 50 (IC50) of each compound, the data were fitted to a four-parameter logistic (4PL) model in python, with fixed parameters for the minimum and maximum (top=100 and bottom=0), and the IC50 was extracted from the fitted curve. For curves with R2 values less than 0.7 the curve was considered unreliable and the IC50 will be reported as interpolated.

### Flow cytometry

Cells were seeded in 6-well plates at approximately 500,000 cells per well, induced with doxycycline (1 µg/mL) for the indicated periods, then washed twice with PBS, detached by trypsinization, pelleted at 350 × g for 4 min, washed once in PBS, and resuspended at approximately 1 × 10⁶ cells/mL. Samples were acquired on a BD FACSymphony A5 Cell Analyzer using a 488 nm laser (FITC-A channel, emission 530/30 nm). Between 5,000 and 10,000 single-cell events were acquired per sample. Live cells were gated on FSC-A/SSC-A; doublets were excluded on SSC-W/SSC-A. Data were analysed with FlowJo software (BD Biosciences, version 10).

### High-content imaging

High-content fluorescence imaging was performed on an ImageXpress Micro Confocal system (IXM-C; Molecular Devices) in widefield mode using a 20× objective (NA 0.45). Hoechst 33342 was detected in the DAPI channel (excitation 377/50 nm, emission 447/60 nm) and reconstituted sfGFP in the FITC channel (excitation 482/35 nm, emission 525/50 nm). Three fields per well were acquired. Image analysis was performed in MetaXpress software (version 6.7) using nuclear segmentation (Hoechst-based) followed by radial expansion of the nuclear mask to approximate the cytoplasmic compartment; per-cell average sfGFP intensity was extracted from within this bounded region.

### Assay performance metrics

The quality of the LIPS-ASYN assay was evaluated using four complementary statistical parameters, calculated from induced (Doxy+) and non-induced (Doxy-) DMSO control populations on each plate. The Z′-factor quantifies assay separation between positive and negative controls.Z’-factor was calculated as follow:

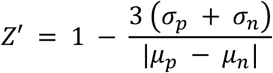

- *σ*_p_ is the standard deviation of the positive control,
- *σ*_n_ is the standard deviation of the negative control,
- *μ*_p_ is the mean of the positive control, and
- *μ*_n_is the mean of the negative control.

### Coefficient of Variation (%CV)

The %CV was used to assess the relative variability of signal within replicate wells:

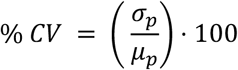

where σ is the standard deviation and µ is the mean of the positive control population (doxy-induced). Values are considered optimal with CV < 20 %.

### Signal to Window (SW)

This ratio quantifies the relative position of a sample’s signal within the dynamic range defined by the assay window (positive vs. negative controls):

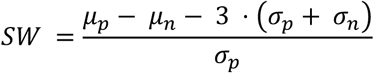

Higher SW values suggest a stronger effect. Optimal values are SW > 2.

### Assay Variability Ratio (AVR)

Lower AVR values indicate better assay quality, as they reflect a wider separation between control populations relative to their variability:

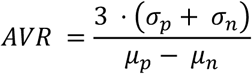

Values AVR < 0.6 are considered optimal.

### Plate coating and cell seeding for HTS

384-well transparent flat-bottom SpectraPlate plates (PerkinElmer) were coated with poly-D-lysine (50 µg/mL, 1 h at 37°C, freshly prepared from a 2 mg/mL stock in sterile-filtered MilliQ water). The coating solution was removed by vacuum aspiration, wells were washed three times with 70 µL sterile MilliQ water, and plates were briefly centrifuged to remove residual liquid under sterile conditions. Cells were seeded at 1,800 cells per well in 45 µL complete DMEM using an Integra Viafill automated liquid dispenser operated within a biological safety cabinet (Day 0).

### Compound dispensing and doxycycline induction

On Day 1, compounds were dispensed using an Echo 650 Acoustic Liquid Handler (Beckman Coulter), which delivers nanoliter volumes contact-free. Fifteen nanoliters of each compound dissolved in DMSO at 10 mM were transferred per well, yielding a final concentration of 3 µM in a total volume of 45 µL, with DMSO below 0.1% (v/v). Vehicle control wells received an equivalent volume of DMSO. One hour after compound dispensing, doxycycline was added to 1 µg/mL final concentration by addition of 5 µL of 10 µg/mL stock using the Viafill at slow speed. Each 384-well plate included four control columns: Doxy− DMSO vehicle (columns 1 and 24) and Doxy+ DMSO vehicle (columns 2 and 23), enabling per-plate Z′-factor calculation throughout the campaign.

### Primary screening and compound libraries

One compound librarys was screened: the MicroSource Spectrum Collection (2,000 compounds encompassing FDA/EMA-approved drugs, tested in duplicate across 14 384-well plates. On Day 2 (24 h after doxycycline induction), cells were fixed with 4% PFA (16 µL of 16% stock, 12 min, room temperature) using a BioTek EL406 Washer Dispenser (Agilent), washed twice with 70 µL PBS, stained with Hoechst 33342 (1 µg/mL), and imaged on the IXM-C.

### Hit identification and PAINS filtering

Per-cell average sfGFP intensities were normalized to the plate-specific Doxy+ DMSO control. Hits were identified by an IQR-based outlier criterion: compounds whose normalized sfGFP intensity fell below Q1 − 1.5 × IQR (reducers) or exceeded Q3 + 1.5 × IQR (enhancers) in both technical replicates were retained as primary hits. All 90 initial hits were filtered against the Pan-Assay Interference Compounds (PAINS) database using ZINC15 and SwissADME. Following removal of 18 compounds, 72 confirmed hits were retained comprising 25 sfGFP reducers and 47 sfGFP enhancers.

### Hit prioritization: focus on sfGFP reducers

Given the primary therapeutic rationale of reducing cellular α-synuclein levels as a disease-modifying strategy in synucleinopathies, subsequent analyses were focused exclusively on the 25 sfGFP-reducing hits. Compounds were ranked by normalized CellGFP % DMSO (decreasing), subject to a minimum normalized cell count threshold of ≥ 50% of DMSO control at the screening concentration (3 µM), used as a proxy for absence of overt cytotoxicity. This criterion identified 5 viable reducers as priority candidates for dose-response validation. The complete list of sfGFP enhancers is reported in Supplementary Tables 2-3 for reference but was not pursued further in this study.

### Dose-response characterization

Top-ranked sfGFP reducers were profiled across an eight-point half-log concentration series (0.003-10 µM) in triplicate wells per concentration using the same 384-well automated workflow. Dose-response curves were fitted with a four-parameter logistic (4PL) model. For sfGFP curves, the top was anchored at 100% (DMSO control) and the bottom set to float. The imaging-derived EC₅₀ and CC₅₀ (from cell-count co-fit) were extracted. Estimates with R² < 0.7 or outside the tested range were reported as interpolated values (ψ) by log-linear interpolation, or as not reached (n.r.) or not determined (n.d.) where appropriate. In parallel, each compound was characterized by: (i) western blot quantification of total ASYN-GFP_11_ protein, yielding a protein-level ED₅₀ and LD₅₀ by 4PL fitting; and (ii) resazurin viability assay reporting cell viability as percentage of DMSO control at 10 µM. Statistical significance was assessed by one-way ANOVA with Dunnett’s post-hoc test.

### Endogenous α-synuclein validation in SK-MEL-5 cells

To assess the effect of selected hits on endogenous α-synuclein levels in a physiologically relevant cellular context, SK-MEL-5 cells, a human melanoma cell line expressing detectable levels of endogenous α-synuclein ^25^, were used as an orthogonal validation model independent of the LIPS-ASYN overexpression system. SK-MEL-5 cells were maintained in DMEM supplemented with 10% FBS, 1% L-glutamine, and 1% penicillin-streptomycin at 37°C with 5% CO₂. For treatment experiments, cells were seeded in 6-well plates and treated with gedunin or phenoxybenzamine hydrochloride at 3 µM or 10 µM for 24, 48, or 72 h with DMSO as vehicle. Cells were harvested at each timepoint, lysed, and subjected to western blot analysis using the anti-α-synuclein Syn-1 antibody (BD Biosciences, 610787; 1:1,000). Cell viability was assessed in parallel by resazurin assay.

### Statistical analysis

All quantitative data are expressed as mean ± SD unless otherwise stated. Dose-response curves were fitted using a 4PL sigmoidal model in RStudio. One-way ANOVA with Dunnett’s post-hoc test was used for dose-response experiments. Two-way ANOVA with Dunnett’s post-hoc test was applied for SK-MEL-5 endogenous validation experiments, with concentration and time as the two independent factors. Z′-factors, %CV, SW, and AVR were computed per plate as described above. All statistical analyses were performed in RStudio or GraphPad Prism (version 8.0). Graphical representations were generated using ggplot2, tidyr (R), and matplotlib/seaborn (Python).

---

**Figure S1.**
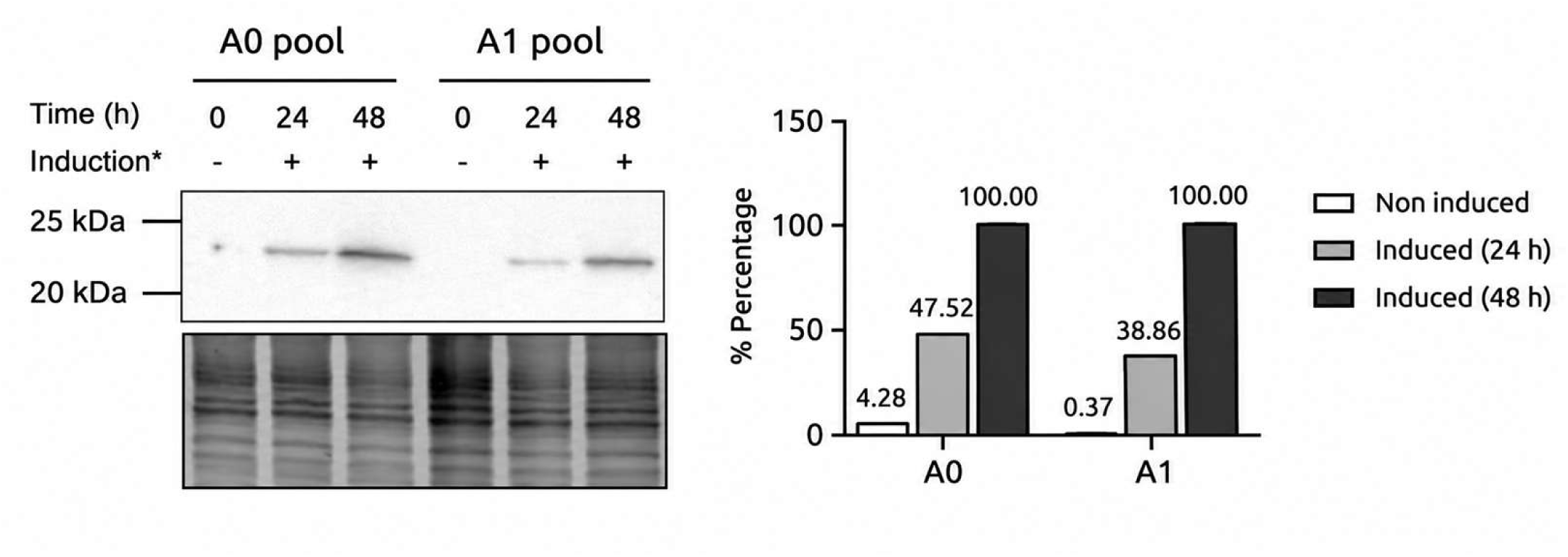
Western blot characterization of HEK293 Flp-In™ T-REx™ hygromycin/blasticidin-resistant (HB) pools expressing inducible ASYN-GFP_11_. Western blot analysis of HB-resistant pools A0 and A1 following doxycycline induction (1 µg/mL). Samples were collected at 0 h (-), 24 h, and 48 h post-induction and probed with an anti-α-synuclein antibody (Syn-1; BD Biosciences, 610787; 1:1,000), after fixation of proteins to the PVDF membrane with 4% paraformaldehyde to improve retention of the low-molecular-weight α-synuclein. HRP-conjugated anti-mouse secondary antibody was used at 1:5,000. Total protein loading was assessed by Stain-Free UV detection (bottom panel). No detectable ASYN-GFP_11_ signal was observed in either pool in the absence of doxycycline, confirming tight transcriptional control by the Tet-On system. A doxycycline-dependent band at approximately 21 kDa, consistent with the predicted molecular weight of the ASYN-GFP_11_ fusion protein, was detected at 24 hours and increased in intensity at 48 hours in both pools. Bar graph (right) shows densitometric quantification of ASYN-GFP_11_ band intensity, normalised to total protein loading and expressed as percentage of the 48-hour induced condition for each pool. Both pools A0 and A1 showed comparable induction kinetics and were carried forward for lentiviral transduction with GFP_1-10_^Cyt^.

**Figure S2.**
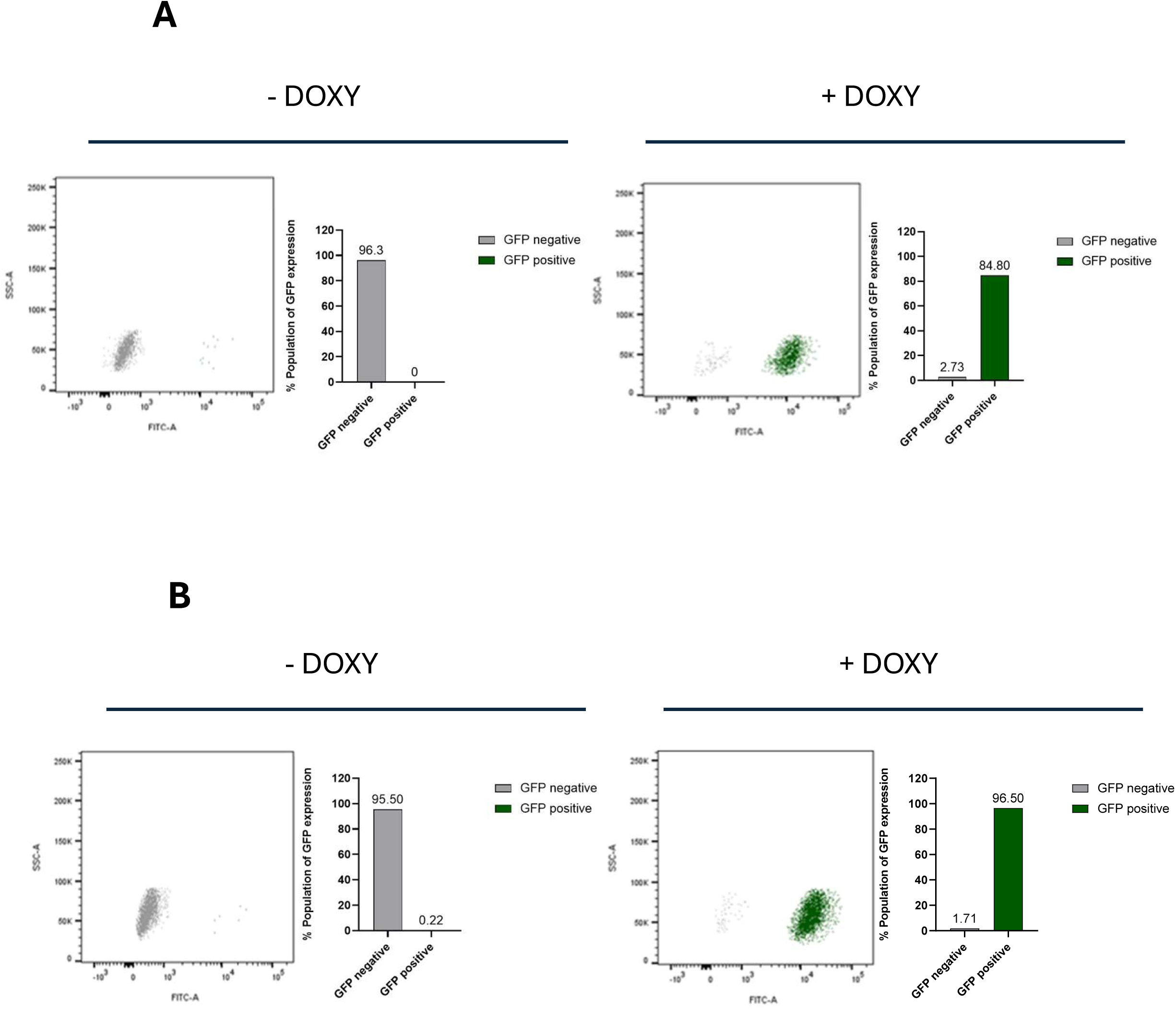
Flow cytometry analysis of LIPS-ASYN candidate clones #9 and #20. (A) Flow cytometry analysis of clone #9 (HEK293 Flp-In™ ASYN-GFP_11_ + GFP_1-10_^Cyt^) 24 hours after induction with doxycycline (1 µg/mL). Dot plots (SSC-A vs. FITC-A) and bar graphs showing the percentage of GFP-negative and GFP-positive cells are presented for non-induced (-Doxy) and doxycycline-induced (+Doxy) conditions. Clone #9 showed 0% GFP-positive cells in uninduced conditions and 84.80% GFP-positive cells upon induction. (B) Flow cytometry analysis of clone #20 performed as described in (A). Clone #20 showed 0.22% GFP-positive cells in uninduced conditions and 96.50% GFP-positive cells upon induction. Both clones demonstrated doxycycline-dependent reconstitution of sfGFP fluorescence with low basal signal. Clone #4 was selected over clones #9 and #20 for all subsequent experiments on the basis of its superior and more consistent Z′-factor values across the induction time cyourse (see Supplementary Figure 3). Fluorescence intensity was measured on a BD FACSymphony A5 Cell Analyzer using a 488 nm laser. Data were analyzed with FlowJo software (version 10).

**Figure S3.**
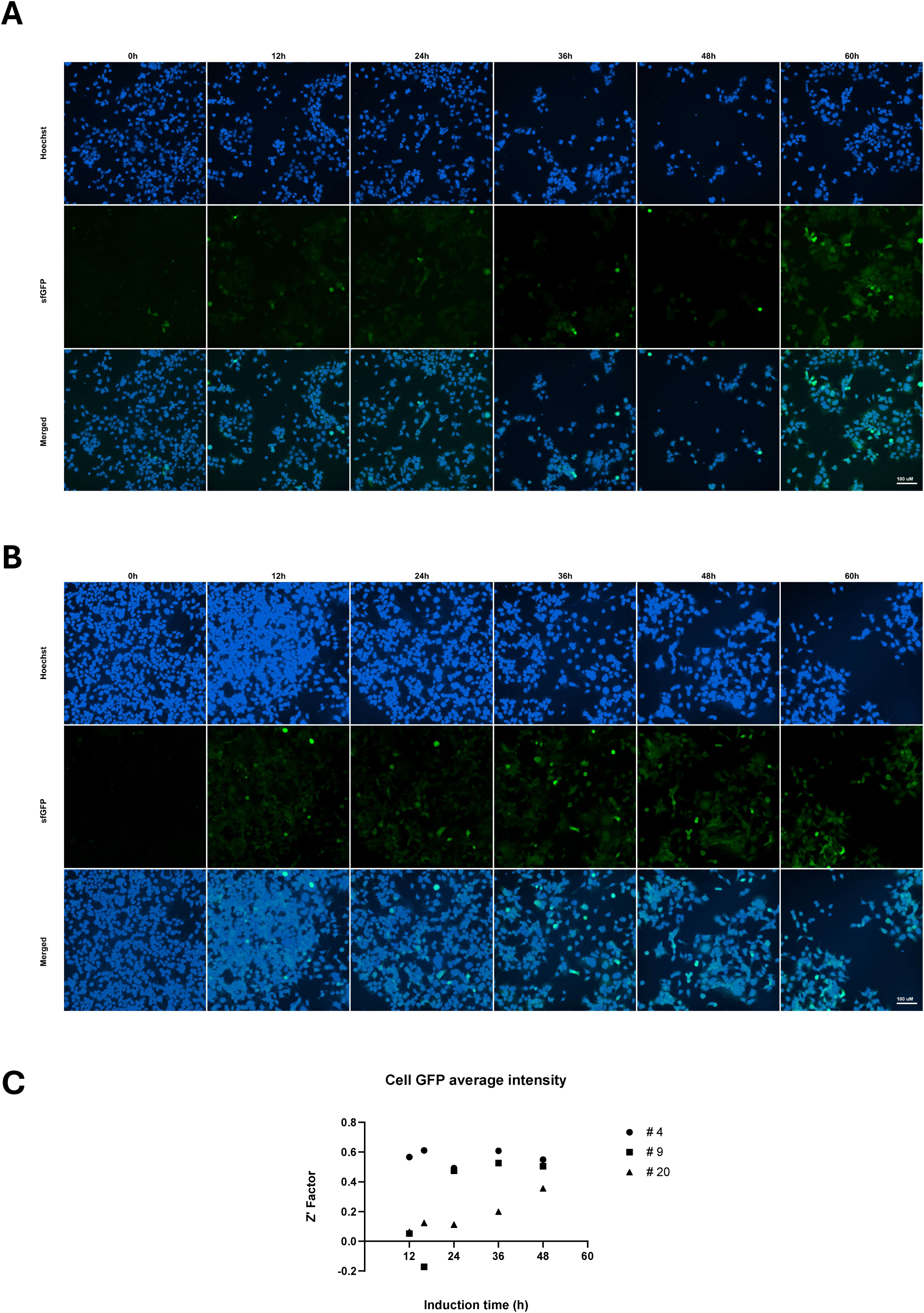
High-content imaging time-course and Z′-factor comparison of LIPS-ASYN candidate clones. (A) Representative high-content fluorescence images of clone #9 acquired at 0, 12, 16, 24, 36, and 48 hours after doxycycline induction (1 µg/mL). For each time point, three channels are shown: Hoechst nuclear stain (405 nm, blue), reconstituted sfGFP signal (488 nm, green), and merged image. A progressive increase in cytoplasmic sfGFP signal is observed from 12 hours onward, consistent with the time-dependent accumulation of ASYN-GFP_11_. (B) Representative high-content fluorescence images of clone #20 acquired as described in (A), showing comparable induction kinetics with a progressive increase in sfGFP signal from 12 hours onward. Images were acquired on the ImageXpress Micro Confocal system (IXM-C; Molecular Devices) in widefield mode using a 20× objective. Scale bar, 100 µm. (C) Z′-factor analysis of clones #4, #9, and #20 over a 48-hour doxycycline induction time course, calculated from per-cell average sfGFP intensities extracted by the MetaXpress whole-cell segmentation pipeline. Clone #4 (circles) consistently exhibited the highest Z′-factor values across all time points, exceeding 0.5 from 12 hours onward, while clones #9 (squares) and #20 (triangles) showed greater temporal variability and lower peak values. On the basis of these results, clone #4 was selected as the optimal line for all subsequent screening experiments.

**Figure S4.**
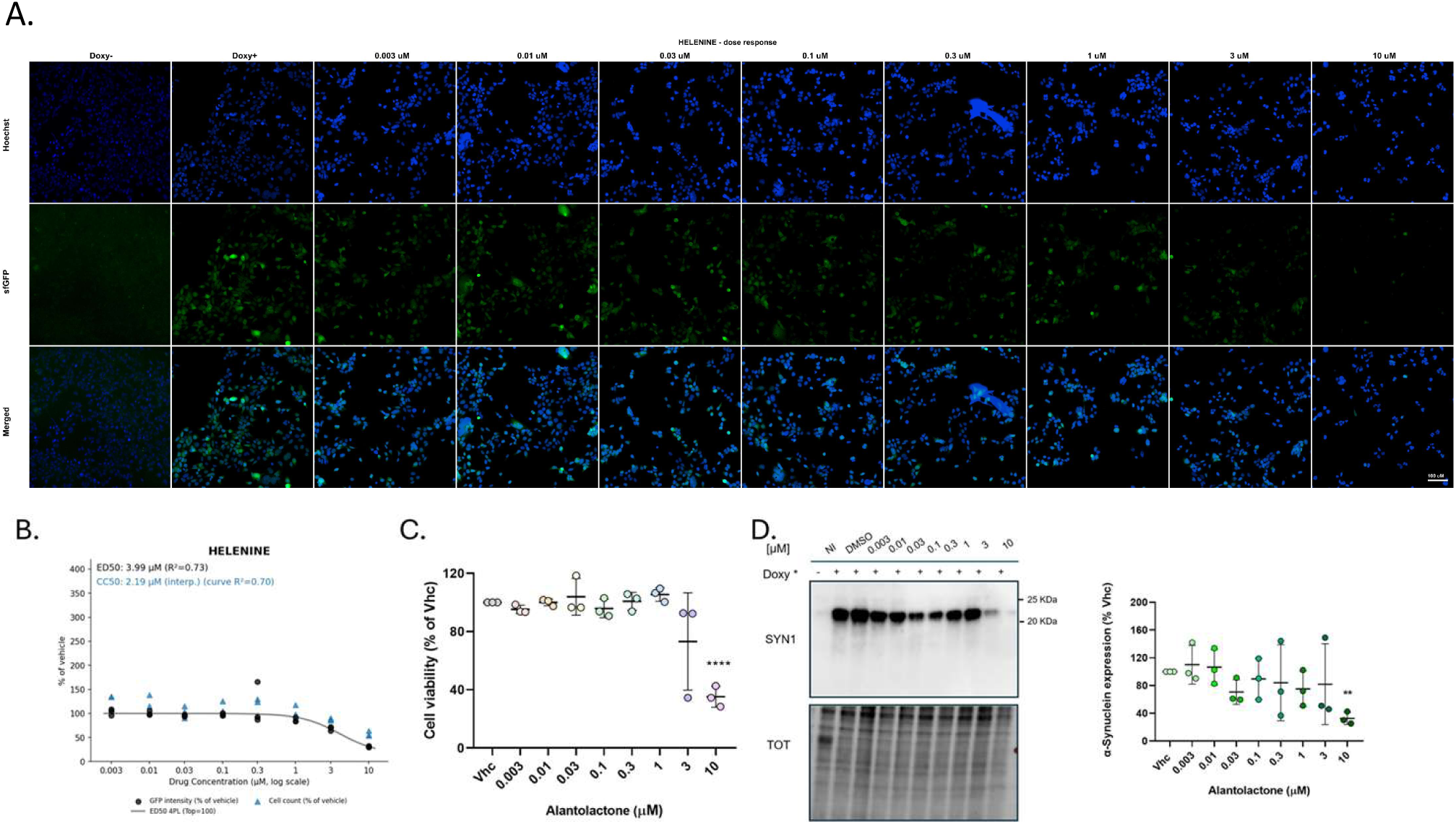
Dose-response characterization of helenine (alantolactone) in the LIPS-ASYN model. (A) Representative high-content images of clone #4 across the eight-point half-log dilution series (0.003-10 µM) with the DMSO (Doxy−/Doxy+) control columns, shown as merged Hoechst (405 nm, blue) andsfGFP (488 nm, green) channels. (B) Four-parameter logistic (4PL) fit of the per-cell average sfGFP intensity (ASYN signal; EC_50_ = 3.99 µM, R2 = 0.73) with the imaging-derived cell-count viability co-fit, which did not reach 50% cytotoxicity within the tested range (CC_50_ > 10 µM; n = 8). (C) Orthogonal resazurin viability assay (IC_50_). (D) Representative total-α-synuclein western blot (anti-α-synuclein, Syn-1) with the corresponding total-protein loading control and band-intensity quantification (left). Interpolated protein-level EC_50_ = 3.88 µM (wet; LD_50_ = 6.26 µM, interpolated).

**Figure S5.**
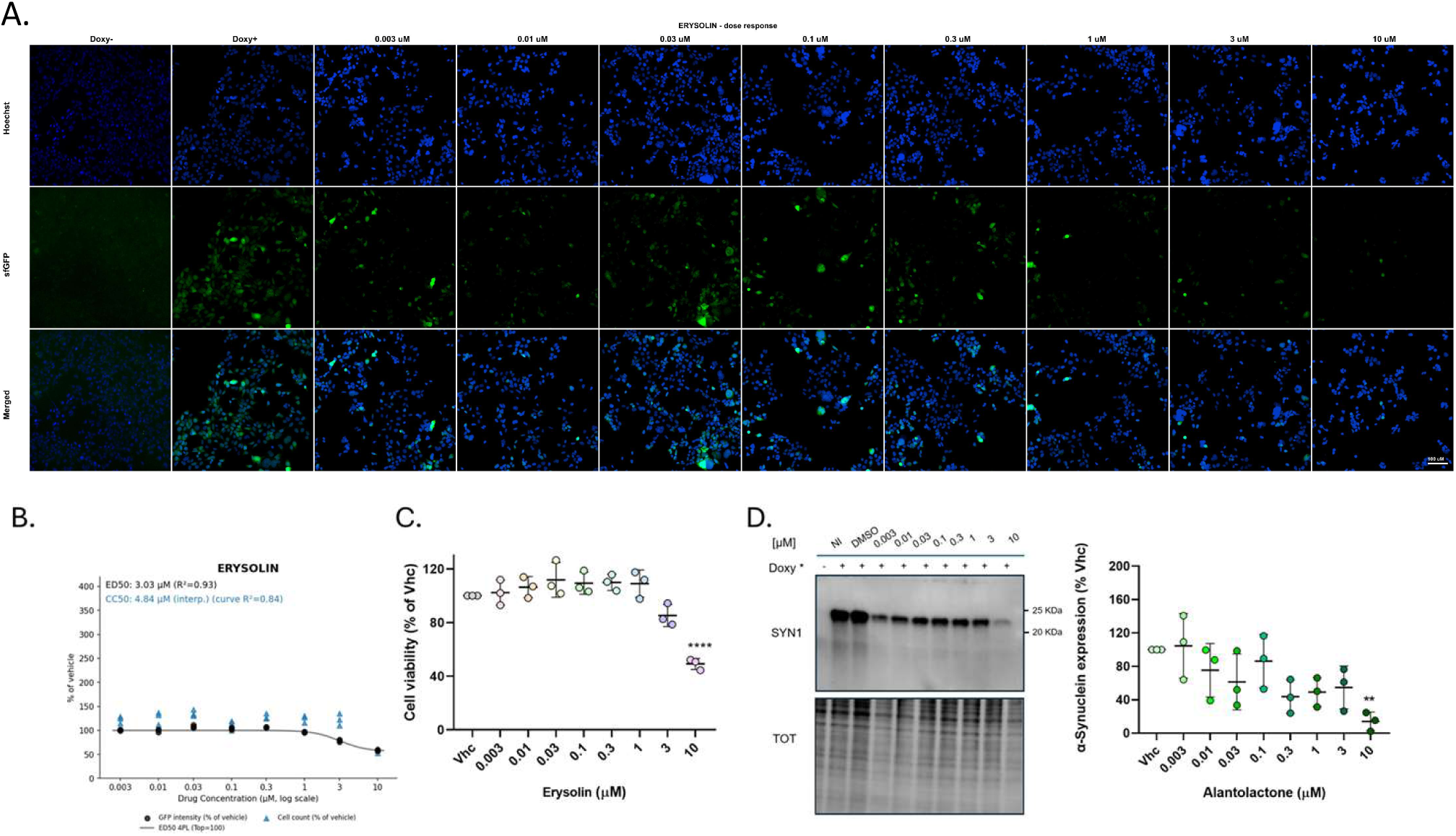
Dose-response characterization of erysolin in the LIPS-ASYN model. (A) Representative high-content images of clone #4 across the eight-point half-log dilution series (0.003-10 µM) with the DMSO (Doxy−/Doxy+) control columns, shown as merged Hoechst (405 nm, blue) and sfGFP (488 nm, green) channels. (B) Four-parameter logistic (4PL) fit of the per-cell average sfGFP intensity (ASYN signal; EC_50_ = 3.03 µM, R2 = 0.93) with the imaging-derived cell-count viability co-fit, which did not reach 50% cytotoxicity within the tested range (CC_50_ > 10 µM; n = 8). (C) Orthogonal resazurin viability assay (IC_50_). (D) Representative total-α-synuclein western blot (anti-α-synuclein, Syn-1) with the corresponding total-protein loading control and band-intensity quantification (left). Interpolated protein-level EC_50_ = 0.20 µM (wet; LD_50_ = 9.71 µM, interpolated).

**Figure S6.**
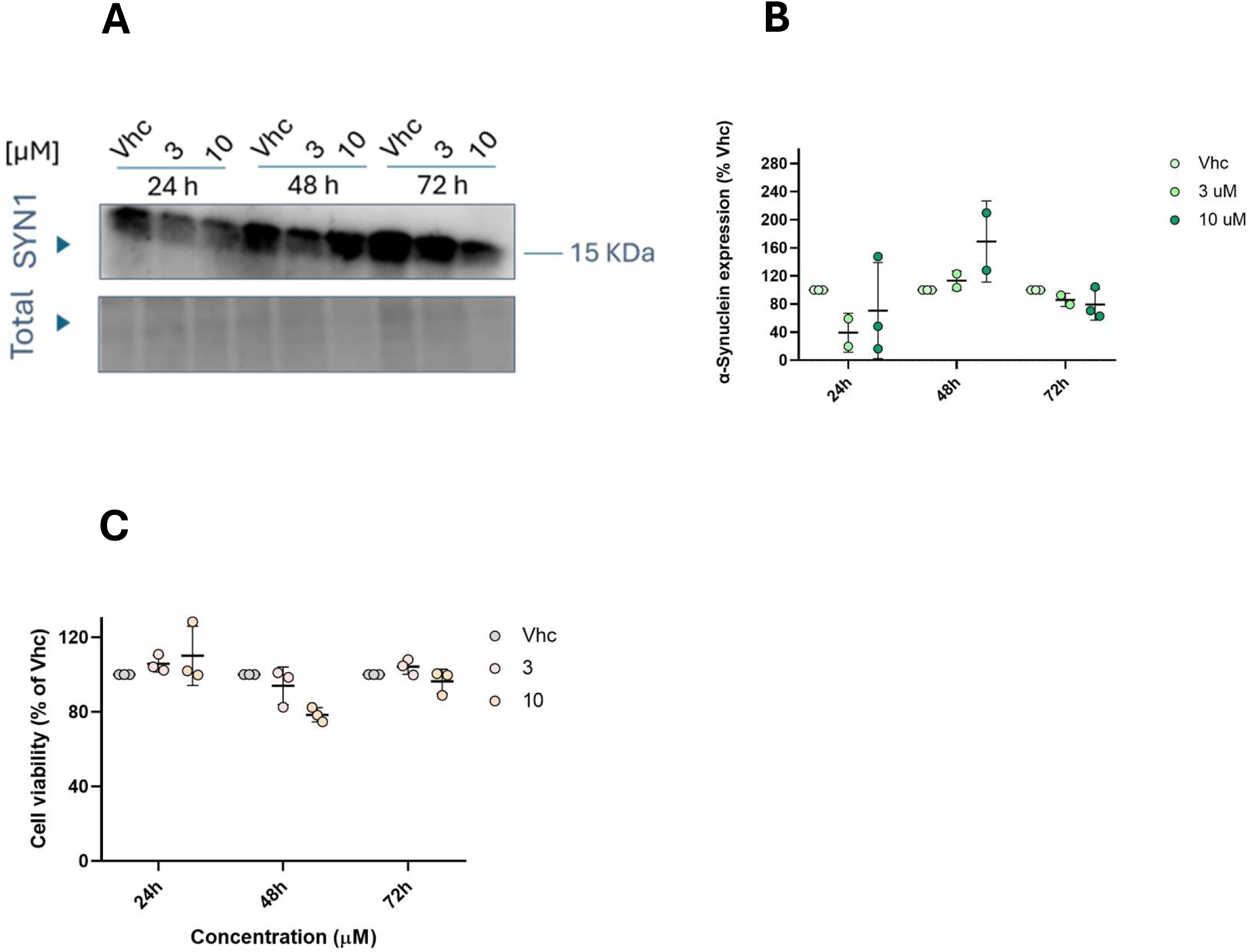
Effect of phenoxybenzamine hydrochloride on endogenous α-synuclein levels in SK-MEL-5 cells. (A) Western blot analysis of endogenous α-synuclein levels in SK-MEL-5 cells treated with phenoxybenzamine hydrochloride at 3 µM and 10 µM for 24, 48, and 72 hours. Cells were lysed and analysed by western blot using the anti-α-synuclein antibody Syn-1. Total protein loading was assessed by Stain-Free UV detection (bottom panel). (B) Densitometric quantification of α-synuclein band intensity from three independent biological replicates, normalized to total protein loading and expressed as percentage of vehicle control (Vhc). Statistical analysis was performed by two-way ANOVA with Dunnett’s post-hoc test. No statistically significant reduction in α-synuclein expression was observed at any timepoint or concentration tested. The high inter-replicate variability and absence of a consistent dose-dependent trend indicate that phenoxybenzamine hydrochloride does not produce a robust or reproducible suppression of endogenous α-synuclein levels in SK-MEL-5 cells under the conditions examined. Data are expressed as mean ± SD (n = 3 biological replicates). (C) Cell viability of SK-MEL-5 cells treated with phenoxybenzamine hydrochloride at 3 µM and 10 µM for 24, 48, and 72 hours, assessed by resazurin metabolic viability assay and expressed as percentage of vehicle control (Vhc). Cell viability remained above 80% at all conditions and timepoints tested, confirming the absence of cytotoxic effects within the tested concentration range. Data are expressed as mean ± SD (n = 3 biological replicates).

**Supplementary Table 1.**
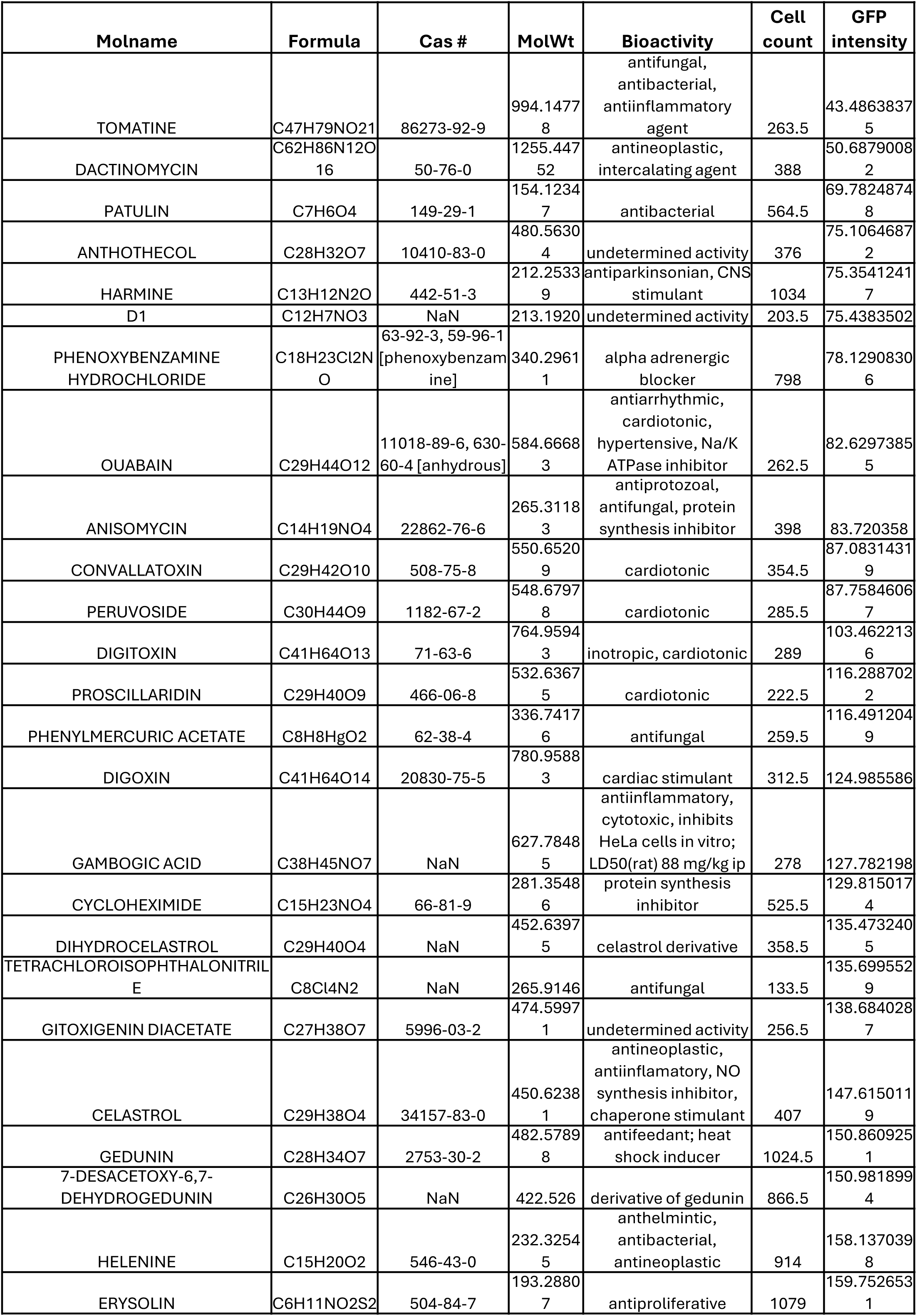
Complete list of sfGFP reducers identified in the primary LIPS-ASYN screen. All 25 compounds producing a significant reduction in sfGFP signal in both technical replicates, after PAINS filtering, ranked by increasing GFP intensity (% DMSO control). Molecular formula, CAS number, molecular weight, and known bioactivity are reported for each compound. Cell count and GFP intensity values represent the mean of two technical replicates expressed as absolute MetaXpress units.

**Supplementary Table 2.**
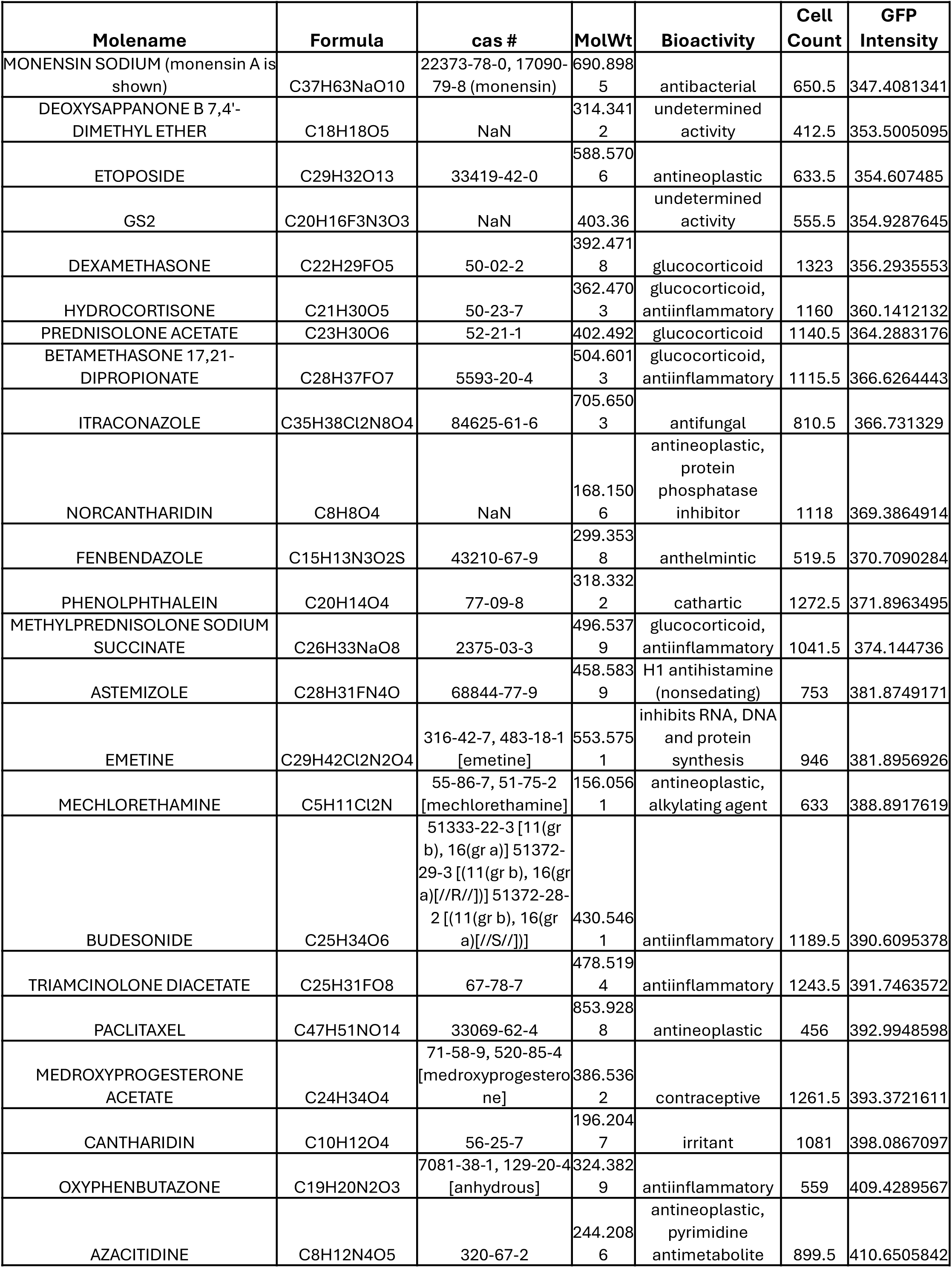
Complete list of sfGFP enhancers identified in the primary LIPS-ASYN screen (part 1 of 2). First part of the complete list of compounds producing a significant increase in sfGFP signal in both technical replicates, after PAINS filtering, ranked by increasing GFP intensity (% DMSO control). Molecular formula, CAS number, molecular weight, and known bioactivity are reported for each compound. Cell count and GFP intensity values represent the mean of two technical replicates expressed as absolute MetaXpress units.

**Supplementary Table 3.** Complete list of sfGFP enhancers identified in the primary LIPS-ASYN screen (part 2 of 2). Second part of the complete list of sfGFP enhancers, continued from Supplementary Table 2. Same format and reporting criteria as described before.

| **Molename** | **Formula** | **cas #** | **MolWt** | **Bioactivity** | **Cell Count** | **GFP Intensity** |
|---|---|---|---|---|---|---|
| PARAROSANILINE PAMOATE | C42H33N3O6 | 7232-51-1, 569-61-9 [pararosaniline] | 675.7478 | anthelmintic, antischistosomal | 807 | 433.3922239 |
| PICROPODOPHYLLOTOXIN ACETATE | C24H24O9 | NaN | 456.4535 | undetermined activity | 475 | 436.3244364 |
| LC2 | C24H18BrN3O2 | NaN | 460.331 | undetermined activity | 548 | 444.3957687 |
| TETRANDRINE | C38H42N2O6 | 518-34-3 | 622.7682 | analgesic, antineoplastic, antihypertensive, lymphotoxin | 1059 | 448.0020032 |
| DEOXYSAPPANONE B 7,3'-DIMETHYL ETHER ACETATE | C20H20O6 | NaN | 356.3788 | undetermined activity | 295 | 469.0089188 |
| TERFENADINE | C32H41NO2 | 50679-08-8 | 471.6891 | H1 antihistamine, nonsedating | 785.5 | 526.6484816 |
| GRAMICIDIN | C60H92N12O10 | 1405-97-6 | 1141.477 | antibacterial | 305.5 | 528.2043269 |
| PENFLURIDOL | C28H27ClF5NO | 26864-56-2 | 523.9785 | antipsychotic | 480 | 553.1385141 |
| ALBENDAZOLE | C12H15N3O2S | 54965-21-8 | 265.3363 | anthelmintic | 421 | 562.7317038 |
| MEBENDAZOLE | C16H13N3O3 | 31431-39-7 | 295.3003 | anthelmintic | 469 | 577.3920707 |
| CP2 | C20H16BrN3O3 | NaN | 426.27 | undetermined activity | 467.5 | 578.5050094 |
| PODOPHYLLOTOXIN ACETATE | C24H24O9 | NaN | 456.4535 | undetermined activity | 459.5 | 588.719935 |
| VINCRISTINE SULFATE | C46H58N4O14S | 2068-78-2 | 923.0576 | antineoplastic | 345.5 | 592.7175051 |
| COLCHICINE | C22H25NO6 | 64-86-8 | 399.4477 | antimitotic, antigout agent | 434 | 602.4529316 |
| GIO2 | C20H16IN3O3 | NaN | 473.27 | undetermined activity | 389.5 | 604.057643 |
| GC6 | C19H16IN3O3 | NaN | 461.259 | undetermined activity | 449.5 | 606.7046855 |
| E2 | C20H19N3O3 | NaN | 349.39 | undetermined activity | 464 | 610.3208619 |
| VINBLASTINE SULFATE | C46H60N4O13S | 143-67-9, 865-21-4 [vinblastine] | 909.0741 | antineoplastic, spindle poison | 395 | 614.529235 |
| PODOFILOX | C22H22O8 | 518-28-5 | 414.4158 | antineoplastic, inhibits microtubule assembly, and human DNA topoisomerase II; antimitotic agent | 362.5 | 626.5051784 |
| PICROPODOPHYLLOTOXIN | C24H24O9 | NaN | 456.4535 | antineoplastic; 10% cytotoxicity of podophyllotoxin | 433.5 | 629.935138 |
| 4'-DEMETHYLEPIPODOPHYLLOTOXIN | C21H20O8 | NaN | 400.3888 | antineoplastic | 481 | 634.2646938 |
| TRIAMCINOLONE ACETONIDE | C24H31FO6 | 76-25-5 | 434.5095 | antiinflammatory | 1166.5 | 423.0933372 |
| N,N-HEXAMETHYLENEAMILORIDE | C12H18ClN7O | NaN | 311.7766 | Na/H+ antiporter inhibitor, diuretic | 992.5 | 423.75468 |

**Supplementary Table 4.** Pan-Assay Interference Compounds (PAINS) identified and excluded from the primary LIPS-ASYN screen. Complete list of the 18 compounds excluded from the primary hit list following PAINS filtering using ZINC15 and SwissADME. Molecular formula, CAS number, molecular weight, known bioactivity, and primary screen sfGFP and cell count values are reported for each compound. PAINS compounds were removed prior to hit prioritisation due to their known propensity for assay interference through non-specific mechanisms including autofluorescence, redox cycling, and covalent reactivity.

| **Molname** | **Formula** | **Cas #** | **MolWt** | **Bioactivity** | **Cell Count** | **GFP Intensity** |
|---|---|---|---|---|---|---|
| 1,4-NAPHTHOQUINONE | C10H6O2 | 130-15-4 | 158.1581 | untermined activity | 254.5 | 1139.08865 |
| ACRIFLAVINIUM HYDROCHLORIDE | C14H14ClN3 | 8018-07-3 | 259.7408 | antiinfective, intercalating agent | 779 | 4586.150605 |
| AMSACRINE | C22H20N2O3S | 51264-14-3 | 392.4803 | antineoplastic, immune suppressive | 386 | 437.7595924 |
| DALBERGIONE | C15H12O2 | NaN | 224.2617 | undetermined activity | 555.5 | 423.0172519 |
| DALBERGIONE, 4-METHOXY-4'-HYDROXY- | C16H14O4 | NaN | 242.2334 | undetermined activity | 546 | 373.8622594 |
| DAUNORUBICIN | C27H29NO10 | 20830-81-3 | 527.5329 | antineoplastic | 480 | 82.9967698 |
| DOXORUBICIN | C27H29NO11 | 23214-92-8 | 543.5323 | antineoplastic | 317 | 98.79547842 |
| EPIRUBICIN HYDROCHLORIDE | C27H30ClNO11 | 56390-09-1 | 579.9933 | antineoplastic | 424 | 87.09969501 |
| FLUORESCEIN | C20H12O5 | 2321-07-5 | 332.3156 | corneal trama indicator | 1017 | 5778.305037 |
| GENTIAN VIOLET | C25H30ClN3 | 548-62-9 | 407.991 | antibacterial, anthelmintic | 520.5 | 379.025341 |
| MITOXANTHRONE HYDROCHLORIDE | C22H30Cl2N4O6 | 70476-82-3, 65271-80-9 [mitoxantrone] | 517.4136 | antineoplastic | 292.5 | 81.50078087 |
| NI107 | C20H19IN4O | NaN | 458.303 | undetermined activity | 389.5 | 619.6147672 |
| PYRITHIONE ZINC | C10H10N2O2S2ZN | 13463-41-7 | 319.7014 | antibacterial, antifungal, antiseborrheic | 392.5 | 77.39943921 |
| PYRVINIUM PAMOATE | C49H43N3O6 | 3546-41-6 | 769.9056 | anthelmintic | 622.5 | 507.9389752 |
| QUINACRINE HYDROCHLORIDE | C23H32Cl3N3O | 6151-30-0, 69-05-6 [anhydrous], 83-89-6 [quinacrine] | 472.89 | anthelmintic, antimalarial, intercalating agent | 1003.5 | 590.8767298 |
| ROTENONE | C23H22O6 | 83-79-4 | 394.4282 | acaricide, ectoparasiticide, antineoplastic, mitochondrial poison | 398 | 560.0925194 |
| THIMEROSAL | C9H9HgNaO2S | 54-64-8 | 404.8147 | antiinfective, preservative | 402 | 809.7603305 |
| MERBROMIN | C20H8Br2HgNa2O6 | 129-16-8 | 750.6608 | antibacterial | 1234 | 412.026348 |

